# Acute stress reveals a convergent glucocorticoid response deficit across schizophrenia risk gene models

**DOI:** 10.64898/2026.11.27.769698

**Authors:** Alyssa J. Lawler, Sophia Frank, Joanna Xiong, Ryan A. Szeto, Theresa Oei, Lea Barros, Michael T. Kim, Anssi Pelkonen, Mireia Gomez-Budia, Ninghan Wang, John Jacoby, Jenny Shi, Daniel Kwon, Naeem Nadaf, Vivian Weng, Borislav Dejanovic, Bryan J. Song, Zhanyan Fu, Morgan Sheng, Sandeep Datta, Ville Leinonen, Tarja Malm, Evan Z. Macosko

**Affiliations:** The Stanley Center for Psychiatric Research, The Broad Institute of MIT and Harvard, Cambridge, MA, USA; A.I. Virtanen Institute for Molecular Sciences, University of Eastern Finland, Kuopio, Finland; Department of Neurobiology, Harvard Medical School, Boston MA, USA; AstronauTx, London, UK; Yang Tan Collective and McGovern Institute for Brain Research, Department of Brain and Cognitive Sciences, Massachusetts Institute of Technology, Cambridge, MA, USA; Department of Brain and Cognitive Sciences, Massachusetts Institute of Technology, Cambridge, MA, USA; Institute of Clinical Medicine, University of Eastern Finland, Kuopio, Finland; Department of Neurosurgery, Kuopio University Hospital, Kuopio, Finland; Department of Psychiatry, Massachusetts General Hospital, Boston MA, USA

## Abstract

Genetic studies of psychiatric disorders such as schizophrenia implicate genes with widely differing functions. Cellular and animal models of these genes are usually compared at rest, where shared deficits can be faint and ambiguous. We reasoned that a defined, disease-relevant challenge, such as stress or glucocorticoid stimulus, would make convergent deficits easier to detect and interpret. In cortisol-treated human prefrontal cortex and in acutely stressed mice, schizophrenia-associated loci were enriched among stress-responsive genes. Here, we show that at rest, four newly generated loss-of-function mouse models of functionally distinct schizophrenia risk genes (*Xpo7*, *Cul1*, *Herc1*, and *Rb1cc1*) shared only subtle transcriptomic shifts across many pathways, including corticosteroid signaling. Under stress, all four reacted behaviorally similarly or more strongly than wild type littermates, yet mounted transcriptional responses reduced to 76-86% of wild type. The deficit was most consistent in astrocytes and was cell-autonomous in two strains: cortisol-treated astrocyte cultures from *Xpo7* and *Herc1* strains recapitulated the blunted response, whereas outgroup cultures lacking the Rett syndrome gene *Mecp2* did not. In wild type astrocytes, glutamate uptake dampened the cortisol response, phenocopying the mutant phenotype. Mechanistically, *Xpo7*-deficient astrocytes showed excess glutamate uptake related to reduced protein O-GlcNAcylation levels, and restricting uptake restored the response. Diverse schizophrenia risk genes thus share an impaired glucocorticoid response, made evident and interpretable by a defined stress challenge.

## Introduction

A central challenge in the interpretation of the genetics of common disease is to understand how risk genes with unrelated molecular functions converge on a single clinical syndrome. Schizophrenia is a highly representative example: it is estimated to be 60-80% heritable^1^, and genetics efforts have identified numerous risk loci^2–4^ with wide-ranging functions, from neurotransmitter receptors, to chromatin modifiers and regulators of proteostasis^5^. Among these, ultra-rare protein-truncating variants are especially informative, being highly penetrant and nominating individual genes as critical nodes in disease pathology^6,7^. The phenotypes of mice carrying such variants are, however, as varied as the genes themselves: *Grin2a* heterozygotes have a hypoactive prefrontal cortex and hyperdopaminergic striatal tone^8^, *Setd1a*-deficient mice show chromatin dysregulation with working memory and social deficits^9,10^, and *Akap11* mutants combine elevated PKA activity with depression-like behaviour^11^. These phenotypes are not mutually exclusive, but are challenging to synthesize into a cohesive disease hypothesis with actionable targets^12^. Indeed, attempts to extract shared signals by comparing models directly have so far returned mostly private effects^13^.

Notably, cross-model comparisons have been almost entirely made in unperturbed animals or cells. This has two limitations: a shared deficit may be faint or absent until the system is challenged, and one that is visible may not be directly linked to a compromised function. Behavioral studies have moved beyond baseline monitoring to include task-based challenges that evoke a clear and interpretable phenotype, e.g. mutant mice that all fail a learning task share a learning deficit. The same is possible at the cellular and molecular levels: 97% of yeast gene deletions show a growth phenotype under some environment perturbation, compared with just 20% at baseline^14^, and genes with similar sensitivity profiles tend to share function^15^. In human immune cells, many regulatory variants are detected only after immune stimulation, and these are enriched for disease-risk loci^16,17^. This convergent function-through-perturbation logic is particularly apt for psychiatric disorders, whose symptoms wax and wane across multiple timescales with environmental influences. We therefore asked whether a common, psychiatrically relevant challenge would expose a deficit shared by genetic models of these disorders.

As a challenge, we chose acute psychological stress–a potent environmental factor with well-established connections to psychosis and stress-related pathology. Psychosocial stress evokes exaggerated striatal dopamine release in schizophrenia patients and in people at high clinical risk^18^, and stressful life events increase relapse hospitalizations among psychosis patients^19^. Reciprocally, in 5-18% of non-psychiatric patients, first-time treatment with high-dose corticosteroids (synthetic stress hormones) elicits temporary psychosis, suggesting acute overlap between these systems^20^.

The response to this challenge is well characterized. Stress rapidly induces the adrenal gland to release glucocorticoids–mainly corticosterone in rodents, and cortisol in humans^21^–which circulate and bind the glucocorticoid receptor (GR) and mineralocorticoid receptor (MR) to regulate gene expression through transcription factor activity^22^. On the timescale of minutes to hours, glucocorticoid signaling drives major molecular and metabolic rearrangements in brain regions relevant to schizophrenia, including the prefrontal cortex^21,23^. Such a sweeping response recruits diverse pathways across cells and circuits, giving disparate genetic mutations many potential ways to impair it. Because the main hormone and its receptors are well known, the same challenge can also be applied to cultured cells.

To compare risk gene models under challenge, we developed four new knockout mouse lines. We prioritized genes that robustly elevate the risk of psychotic disorders and have low pleiotropy with neurodevelopmental disorders^6,7^: the ubiquitin ligases *CUL1* and *HERC1*, the autophagy regulator *RB1CC1*, and the nuclear transportin *XPO7*. Protein-truncating and missense variants in each of these genes are associated with schizophrenia^7^ (odds ratios 2.21-6.95, all genome-wide significant at p < 2.2e-6) and three are additionally associated with bipolar disorder risk^24^ (*CUL1* and *RB1CC1* are genome-wide significant with odds ratios 4.36 and 5.82; *HERC1* is FDR 5% significant with odds ratio 2.00). These genes are broadly expressed, and previous functional studies in mice have mainly focused on peripheral tissues^25–27^. In the nervous system, a conditional neural-specific *Rb1cc1* knockout mouse and a spontaneous missense mutation causing mutant *Herc1* overexpression (*tambaleante*) both showed motor-related phenotypes and cerebellar degeneration^28,29^, while a global *Xpo7* haploinsufficiency mouse model showed cognitive and social behavioral impairments^30^. Therefore the functional convergence of these genes–if any–and their mechanisms of schizophrenia risk remain unclear.

Here, we show that an acute stress challenge exposes a deficit shared by four schizophrenia risk gene knockouts: an impaired response to glucocorticoids. We first characterized typical transcriptional responses to stress and to glucocorticoid signaling in the prefrontal cortex of *ex vivo* human biopsy tissue and *in vivo* mice, revealing hundreds of high-magnitude expression changes enriched for schizophrenia-associated loci. At rest, the four knockout mouse strains shared only subtle transcriptomic shifts, which hinted at altered corticosteroid signaling but were accompanied by many other mutation-specific effects. Under stress, all four reacted behaviorally, yet mounted a blunted transcriptional response compared to their wild type littermates. This was accompanied, in *Xpo7* mice, by global impairment of stress-evoked brain hemodynamic responses. The transcriptional deficit was reproduced in cultured astrocytes, and in *Xpo7* astrocytes, the response could be restored by restricting glutamate uptake. These findings identify impaired glucocorticoid response as a point of convergence amongst functionally diverse schizophrenia risk genes.

## Results

### Acute psychological stress evokes a robust, cell-type-specific transcriptional response

To utilize acute stress as a challenge for identifying convergent genetic effects, we first characterized the normal transcriptional response it evokes in wild-type (WT) mice. We began by comparing several two-hour stress and control perturbations for their effects on brain expression of *Fkbp5*, a highly stress-responsive gene that encodes a negative regulator of GR (Extended Data Fig. 1a). The most effective stress treatments were traditional tube restraint, and confinement in a small container (a lidded cardboard cup) that did not physically compress or constrain the animal. Two-hour confinement significantly increased corticosterone levels (Fig. 1a,b) and the genome-wide effects were highly similar to those of tube restraint stress (rho = 0.88; Extended Data Fig. 1b). By contrast, no *Fkbp5* induction was observed with brief handling, acute social isolation, presentation of a novel object, or water removal for two hours in the homecage, underscoring the salience of the constrained novel environment specifically (Extended Data Fig. 1a). We therefore used confinement stress for the remainder of this study, first performing single-nucleus RNA sequencing (snRNA-seq) on naive and stressed WT mice. We chose to focus on the prefrontal cortex, a brain region at the intersection of stress and schizophrenia neurobiology containing glutamatergic microcircuits that are highly vulnerable to both^31^.

**Figure 1:**
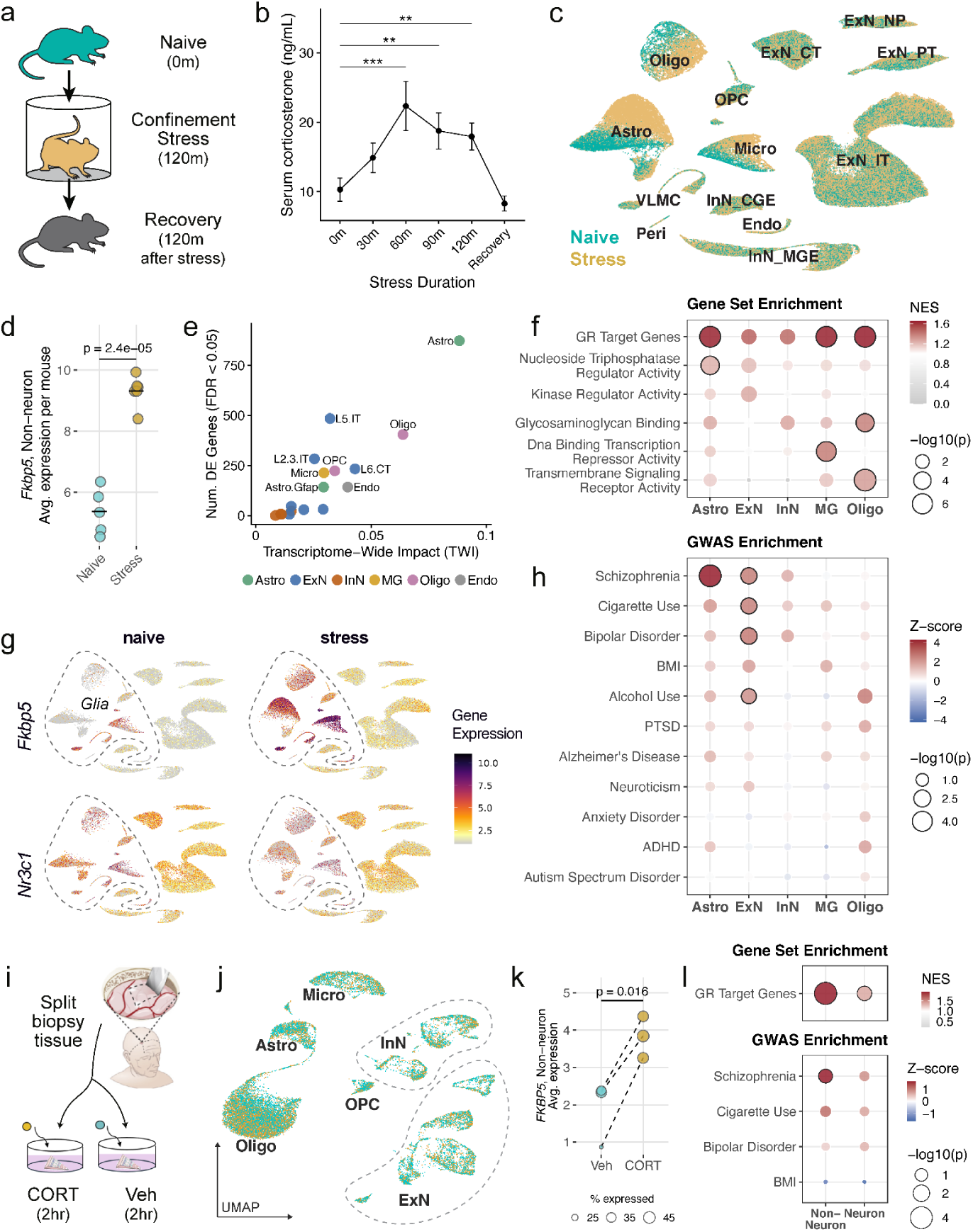
Acute stress signaling intersects schizophrenia risk genetics. a) Experimental paradigm for confinement stress. b) Serum corticosterone across the stress and recovery paradigm (mean ± SEM; n = 10–13 mice per time point). Linear model of log concentration (session and sex as covariates) with Dunnett-adjusted comparisons to 0 min. **p < 0.01, ***p < 0.001. c) UMAP embedding of WT mouse prefrontal cortex snRNA-seq data, colored by stress treatment and annotated by cell class (n = 5 naive, 6 stressed WT mice). d) Aggregated gene expression of *Fkbp5* per mouse in non-neurons with t-test. Black horizontal lines mark the group means. e) Transcriptome-Wide Impact (TWI scalar scores computed with TRADE) and number of differentially expressed genes stress vs. naive (FDR < 0.05) for each cell type, colored by broader cell class. f) Gene set enrichment analysis (GSEA) for stress-affected genes across cell classes. Dot color represents Normalized Enrichment Score (NES); dot size scales with −log10(adjusted p-value). Black outlines denote adjusted p-value < 0.05 after Benjamini-Hochberg correction across all tests within each cell class. g) Normalized expression of genes *Fkbp5* and *Nr3c1* per cell in UMAP space. Non-neuronal clusters are inside the dashed line. h) GWAS enrichment for diverse psychiatric and physiological traits among the human orthologs of mouse stress-affected genes. Dot color indicates MAGMA Z-score; dot size represents −log10(adjusted p-value). i) Experimental paradigm for assessing dynamic cortisol-induced transcriptional effects in living human brain explants. j) UMAP embedding of human gene expression data, colored by treatment. k) Per donor *FKBP5* gene expression in explant glia with vehicle (veh) or cortisol (CORT) treatment. Dot size scales with the percent of glial cells expressing *FKBP5*. The p-value is reported from a paired t-test. l) Selected GSEA and GWAS enrichment analysis for cortisol-responsive genes in human explant brain tissue as in (f,h).

Confinement stress drove robust, sex-independent transcriptomic shifts that easily distinguished stressed mice from naive controls (Fig. 1c,d, Extended Data Fig. 1c,d, Supplementary Tables 1-2). Expanding upon known acute stress signatures, we resolved hundreds of new differentially expressed genes (DEGs), revealing stress as a highly dynamic, cell-type-specific determinant of cell state in the prefrontal cortex. Consistent with reports in other brain regions^32^, astrocytes, oligodendrocytes, and excitatory neurons were highly stress-responsive, while inhibitory neurons were largely unaffected (Fig. 1e,g). Astrocytes had the strongest stress response, both by number of DEGs (872 DEGs FDR < 0.05; all other cell types <500) and threshold-free Transcriptome Wide Impact (TWI) quantification using TRADE^33^ (TWI = 0.088, all other cell types <0.07) (Fig. 1e). Functionally, stress signatures involved genes related to diverse cellular processes including glucocorticoid signaling, synaptic transmission, and the immune response (Fig. 1f, Supplementary Table 3). Moreover, the human orthologs of mouse stress-responsive genes were enriched for psychiatric GWAS signatures, particularly for schizophrenia in astrocytes (Z-score = 4.26, p = 1e-5; Fig. 1h), suggesting molecular overlap between stress pathways and schizophrenia risk. This wild type stress response thus provides a strong, reproducible reference against which to compare the knockouts.

### Cortisol regulates schizophrenia-associated genes in the human brain

To establish whether this overlap is also present in humans, we assayed glucocorticoid signaling directly in intact human brain tissue. We obtained biopsies from the frontal cortex of three living patients undergoing surgery for hydrocephalus, none of whom had a psychiatric history. Each biopsy was divided, and one portion was treated with cortisol for two hours and the other with vehicle before freezing and subsequent paired snRNA-seq and chromatin accessibility profiling (snRNA-seq and snATAC-seq) (Fig. 1i,j, Extended Data Fig. 2a,b).

Cortisol-affected genes in human glia were enriched for known GR target genes (Fig. 1l, Extended Data Fig. 2c,d, Supplementary Table 4) including *FKBP5* (p = 0.016, Fig. 1k). To power GWAS enrichment analysis, we grouped cell classes into neurons (excitatory and inhibitory) and non-neurons (astrocytes, oligodendrocytes, and microglia), taking the union of nominal cortisol-affected gene sets among subclasses. Consistent with the enrichment seen for mouse stress-responsive genes in astrocytes, human cortisol-responsive genes in non-neurons were enriched for schizophrenia GWAS signal (Z-score = 1.66, p = 0.049; Fig. 1l). These analyses indicate that genomic regions associated with schizophrenia risk are engaged by acute cortisol signaling in human brain tissue, supporting the glucocorticoid response as a disease-relevant challenge with which to probe risk gene function.

### Schizophrenia-associated gene knockout mice share subtle differences at rest

To compare risk gene models at rest and under this challenge, we generated four new transgenic mouse strains harboring loss-of-function mutations in the schizophrenia-associated genes *Xpo7*, *Herc1*, *Cul1*, and *Rb1cc1* (Fig. 2a). We verified protein knockdown with mass spectrometry from cortical lysates (Fig. 2b) and by Western blot (Extended Data Fig. 3a; no data for *Herc1*). *Cul1* and *Rb1cc1* knockouts were homozygous lethal, while *Xpo7* and *Herc1* were viable as both heterozygous (HET) and homozygous (KO) mutations, though adult *Herc1* KO mice incurred some spontaneous death events of unknown cause with no prior health concerns (67.5% survival to 6 months, Extended Data Fig. 3b). Male *Herc1* KO mice had overweight tendencies and female *Cul1* mice had underweight tendencies (Extended Data Fig. 3d). Otherwise, all four strains developed and bred normally with no notable deformities. Complete blood count (CBC) analysis revealed no abnormalities except for mild anemia in *Xpo7* mutant mice, a phenotype previously reported in a similar model^26^ (Extended Data Table 1). Under baseline conditions, mutant mice displayed minimal behavioral phenotypes across social recognition, sociability, and novel object recognition, with only *Xpo7* KO mice showing a slight deficit in sociability (Extended Data Fig. 4a-c, *Herc1* not tested). *Xpo7* mutant mice also exhibited deficits in prepulse inhibition, a well-established endophenotype for sensorimotor gating deficits in schizophrenia^34^ (Extended Data Fig. 4d).

**Figure 2:**
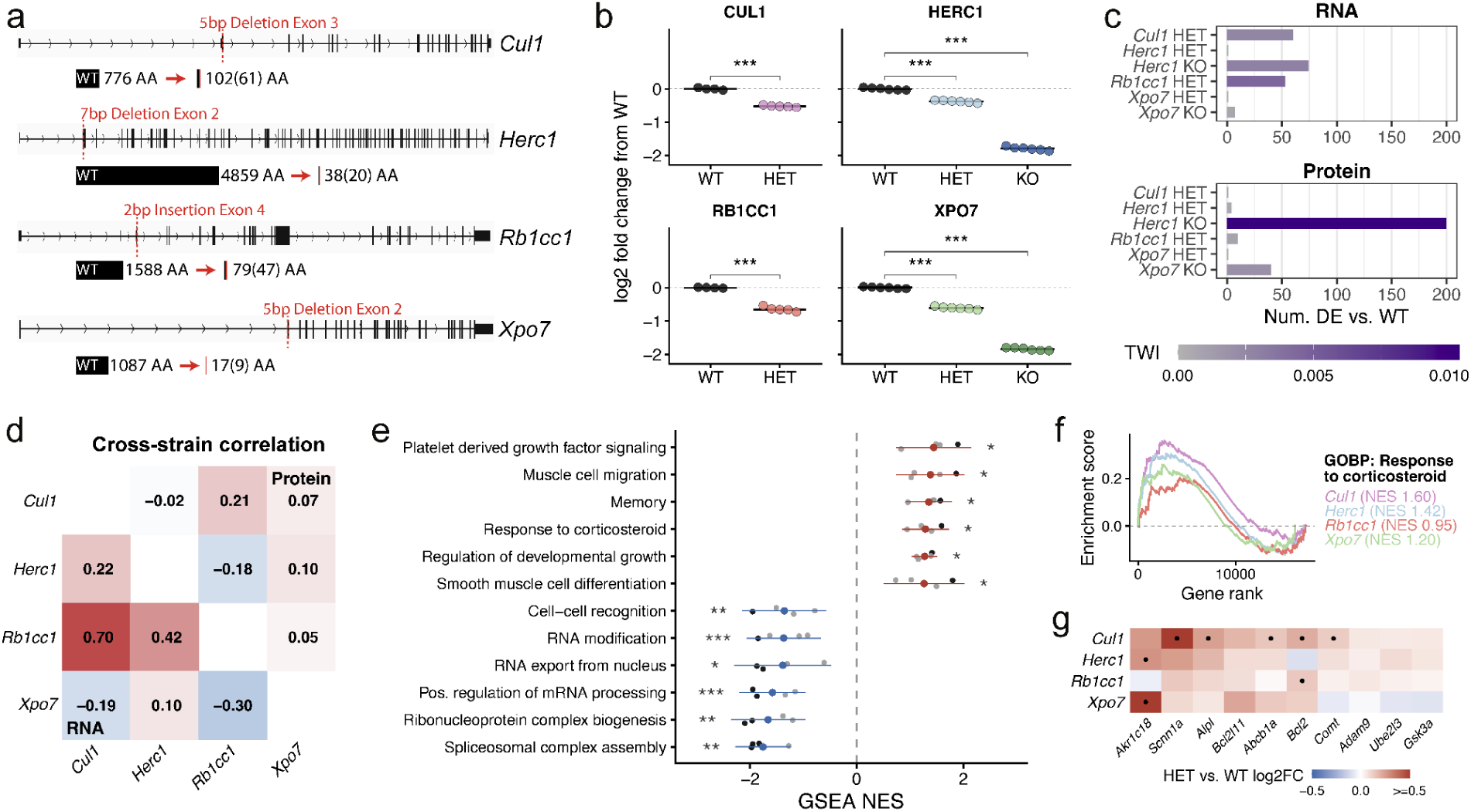
Four new transgenic mouse models of schizophrenia risk gene knockout. a) Genetic mutation scheme for frameshift mutations inducing early protein truncation. The resulting truncated open reading frames are represented as the number of Total(Conserved) amino acids (AA). b) Mass spectrometry proteomics quantification of target knockdown per strain. Points represent individual mice (n = 4-6 per group), horizontal bars show the group mean, and stars denote proteome-wide significance mutant vs. WT. c) Number of differentially expressed proteins and genes (FDR < 0.05 and |log2FoldChange| > 0.25) in risk strains compared to within-strain WT littermates from bulk cortical tissue (n = 3-7 mice per genotype). Bars are colored by the TRADE TWI value for the same contrast. d) Pairwise Pearson correlations between different HET mutants for the logFoldChanges among the union of top 200 differentially expressed genes (bottom triangle) or proteins (top triangle). e) Selected GSEA GO Biological Process (GOBP) pathway enrichments with high concordance across strains. Colored points indicate mean Normalized Enrichment Score (NES) per gene set across the four strains with 95% confidence intervals (CI). Smaller points represent NES values for individual strains, grey = p_adj_>0.05 and black = p_adj_<0.05. Stars map meta-analysis p-value, * p<0.05, ** p<0.01, *** p<0.001. f) Gene rank enrichment curves and Normalized Enrichment Scores (NES) for GOBP term “Response to corticosteroid” per strain. g) Leading edge genes of the “Response to corticosteroid” gene set across strains. Color scales with log2 fold change, mutant vs. within-strain WT mice, and the dot indicates nominal p < 0.05. For *Herc1* and *Xpo7* strains in d-g, only HET are shown.

Because physical and behavioral phenotypes were subtle, we next looked for convergent molecular vulnerabilities across the mutant strains with proteomics and transcriptomics on bulk cortical lysates. At the protein level, differences compared to WT littermates were generally minimal, with 1-50 differentially expressed proteins (DEPs) at FDR < 0.05 (Fig. 2c, Extended Data Fig. 5a). *Herc1* KO mice were the exception, displaying the strongest proteomic shift with 200 DEPs (Fig. 2c, Extended Data Fig. 5a), an intuitive result for the homozygous knockout of a ubiquitin ligase governing protein turnover. We validated top proteomics findings via western blot (Extended Data Fig. 5c; *Herc1*: PCNA, *Rb1cc1*: PCM1, *Xpo7:* OGA, IMPACT, TXN2, and OCIAD2). Furthermore, our unbiased proteomic profiling of the *Xpo7* strain was enriched for XPO7 interactor proteins with nuclear mislocalization in the frontal cortex as previously reported in a different *Xpo7* HET transgenic mouse model^30^ (3-fold enrichment, hypergeometric p = 0.00039). Among potentially affected proteins (top 200 trending mutant vs. WT per strain), we observed no correlation in the mutant log2FoldChange effects across the four strains (Fig. 2d). Despite the lack of correlation, multiple strains shared dysregulation of proteins involved in amino acid metabolism, including pathways that regulate glutamate and glutamine availability (*Herc1* = ASNS, ALDH18A1, GCDH, MCCC1, SLC38A1; *Rb1cc1* = AUH, CKMT1, P4HB; *Xpo7* = BCAT1, PCCA, GCSH, HSD17B10) (Extended Data Fig. 5a, Supplementary Table 5).

Correlations between mutant transcriptomic signatures (top 200 trending genes mutant vs. WT) were also modest, with the strongest overlap between *Rb1cc1* and *Cul1* (pearson r = 0.70, Fig. 2d). Shared effects were small: few individual genes reached significance in more than one strain (Extended Data Fig. 5b, Supplementary Table 6), and Gene Set Enrichment Analysis (GSEA) revealed only subthreshold pathway shifts with concordance across strains, including downregulation of RNA splicing and processing and upregulation of response to corticosteroids (Fig. 2e-g, Supplementary Table 3). This GOBP term *Response to Corticosteroid* is of broad composition containing effectors, targets, and parallel processes of corticosteroid signaling (155 genes); the specific gene set for *GR Target Genes* (71 genes, 17 overlapping *Response to Corticosteroid*) was not nominally significant in any mutant or in the meta-analysis, suggesting regulation of indirect stress programs rather than a baseline increase in GR activity itself. At rest, therefore, the changes shared by the four strains were subtle and were accompanied by other strain-specific effects. We next asked how mutant strains would respond when stress pathways were challenged directly.

### Stress unmasks behavioral and circuit abnormalities in risk gene knockout mice

Before comparing molecular responses to stress, we tested whether mutant mice react to the stressor as their WT littermates do behaviorally, beginning with a classic stress-induced murine behavior, center avoidance in the open field. Two hour confinement stress immediately before the open field test caused increased center avoidance across WT and mutant mice, defined by the percent of time spent on the arena periphery (Extended Data Fig. 4e; WT median naive = 7.92%, median stress difference +2.93%, p = 0.0018; mutant median stress difference +1.07 to +6.08%, pooled p = 0.0003). Relatedly, all genotypes increased wall rearing behaviors after stress, with *Herc1* KO and *Xpo7* KO mice significantly overshooting the WT stress-induced increase (Extended Data Fig. 4f).

We applied Motion Sequencing (MoSeq)^35^, an unsupervised machine-learning based approach to identify sub-second behavioral motifs (called “syllables”) expressed in the open field, to naive mice and to mice tested immediately after two hours of confinement stress across all genotypes (n = 7-15 mice per group, 238 total, including both males and females). To identify the major drivers of variation, we performed principal component analysis (PCA) on features associated with each of the 49 identified syllables, including syllable usage, duration, velocity, and the average distance from the arena center at which each syllable was used. PC1 (9.5% variance) primarily captured velocity-related features, and PC2 (7.0%) distance from the center (Supplementary Table 7). Among these components, stressed mice were clearly displaced from naive mice in every strain (Cohen’s d = 0.8-2.1; all mutant genotypes p_adj_ < 0.05; Fig. 3a), indicating stress-induced behavioral shifts in all groups.

**Figure 3:**
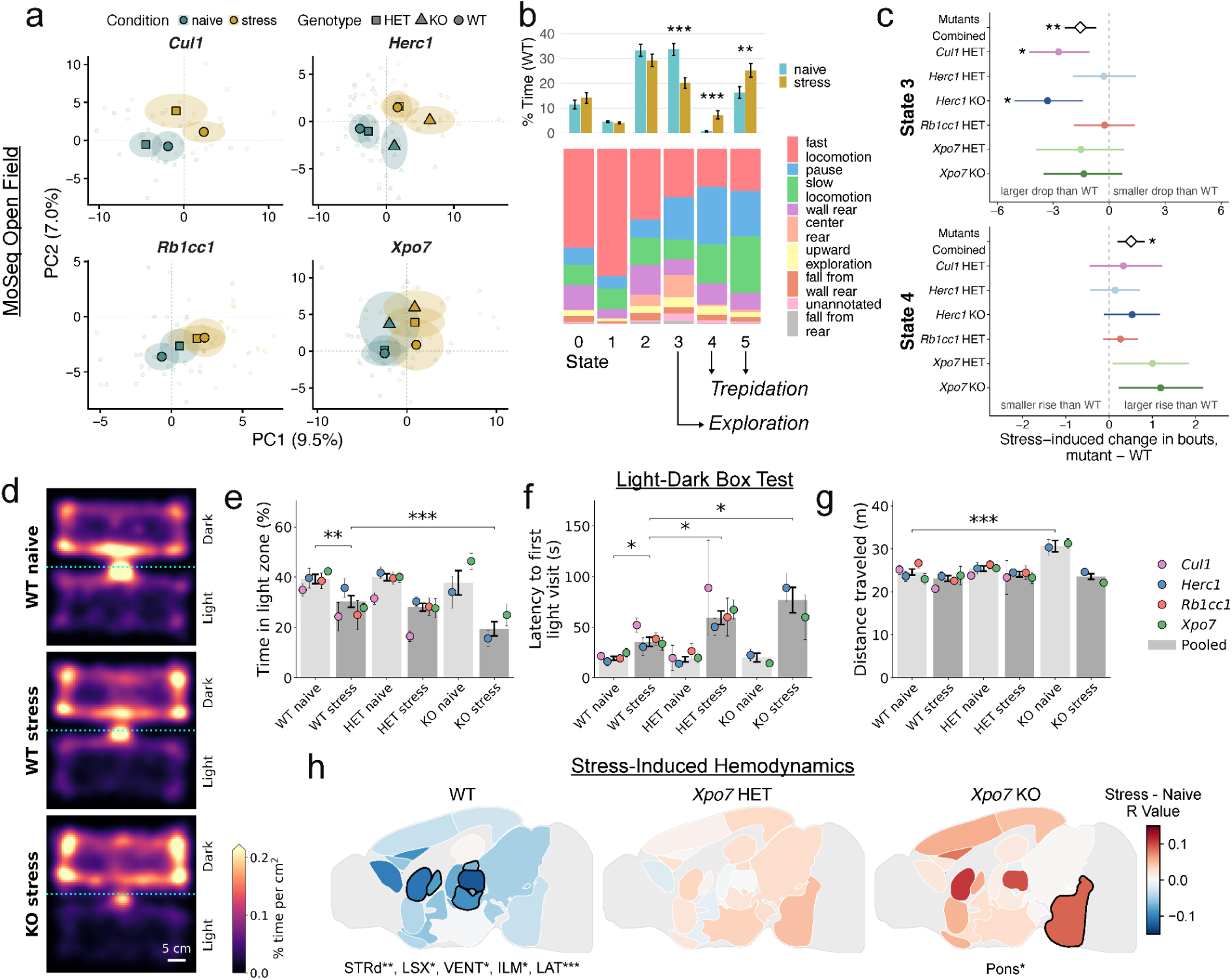
Aberrant stress behaviors and hemodynamics in schizophrenia risk mice. a) MoSeq principal component analysis (PCA) representations by condition and genotype. Small points are individual mice (7-15 per group); large markers are group centroids with 90% CI ellipses. b) Behavioral states identified using shMoSeq. The top bar graph shows overall state usage in WT animals during naive and stress conditions with two-sided Mann-Whitney U tests. The bottom graph shows syllable composition per state, manually annotated by behavioral category. c) Mutant stress response in behavioral states 3 and 4, relative to within-strain WT. Each point is the mutant x stress interaction effect on state bout counts, specifically (mutant stress - mutant naive) - (WT stress - WT naive), with bootstrapped 90% CIs. Therefore, the dashed line at 0 represents the average WT stress effect and the x-axis quantifies comparative mutant stress deviations. Mutants Combined (diamond) averages HET/KO within each strain and then across the four strains for equal-weighted strain contribution, with 90% CIs. Stars represent permutation p-values. d-g) Light-dark box testing across mutant genotypes. d) Occupancy heatmap (% time) from a top-down view of the light-dark box arena, averaged between *Herc1* and *Xpo7* strains (n = 7 *Herc1* and 3-5 *Xpo7* mice per group). The arena contained a closed chamber with dark, opaque walls (“Dark” side) and an open-top chamber with light, opaque walls (“Light” side), denoted by the horizontal dashed line, with a small open door between chambers at the center. e-g) Quantification of light-dark box behaviors; bars represent pooled means ± SE and colored point ranges represent individual strain means ± SE. Statistics show the two-sided pairwise contrast p-values from linear mixed models (lme4/lmerTest) with fixed effects of stress × genotype, sex, strain and cohort, and a random intercept for litter. h) Functional ultrasound imaging results for the confinement stress effect across *Xpo7* genotypes (n = 6-13 per group), visualized on the parasagittal plane 0.9 mm lateral to the midline. R-values represent correlations for medial prefrontal cortex with each other region and color represents the delta R-value (stress - naive) within genotype. Regions with significant stress effects are outlined in black and listed below the anatomical map. All panels * p < 0.05, ** p < 0.01, *** p < 0.001; only significant comparisons shown.

To identify longer-lasting states that organize mouse behaviors, we took advantage of a hierarchical variant of MoSeq called shMoSeq^36^, which identified six such states. Stress altered the usage of three of these states in WT mice: state S3, which is enriched for unsupported rearing and which we interpreted as exploration, was decreased with stress, while states S4 and S5, dominated by slow movements and pauses, and interpreted as trepidation, was increased (Fig. 3b). On average, mutant mouse strains showed an exaggerated stress-induced decrease in state S3 (two-sided permutation p = 0.008) and a larger increase in state S4 (p = 0.019) than their WT littermates, and the direction of both effects was the same in all six mutant genotypes (Fig. 3c).

To confirm that exaggerated behavioral responses in mutants generalized beyond the open-field setting, we assessed mice in the light-dark box test under naive conditions or after confinement stress (Fig. 3d-g). The behaviors of naive mutant mice and naive WT mice were indistinguishable, except for slightly higher velocity in KO mice (Fig. 3g). Confinement stress evoked exaggerated anxiety-like behaviors in mutant mice; WT mice showed an 8.9% reduction in light zone occupancy after stress, while KO mice showed a 18.24% reduction (Fig. 3d,e; KO stress vs. WT stress p = 2.4e-5), and mutant mice showed greater latency to first light zone entry after stress (Fig. 3f; WT = average 35 s; HET = 59 s, p = 0.039; KO = 77 s, p = 0.033). These behavioral consequences only emerged under stress, underscoring the value of state perturbations for revealing latent phenotypes.

Having established that the mutant mice strongly react to acute stress behaviorally, we next asked how the brain itself responds to stress in these mice. In *Xpo7* mice, we measured brain-wide hemodynamic states with or without confinement stress by functional ultrasound imaging, revealing widespread differences in the brain’s reaction to stress. In WT mice, confinement stress caused strong decoupling between the medial prefrontal cortex and other brain regions, including the dorsal striatum (STRd), lateral septal complex (LSX), ventral thalamus (VENT), intralaminar nuclei of the dorsal thalamus (ILM), and the lateral dorsal thalamus (LAT) (each p < 0.05; Fig. 3h). Comparatively, stress caused no such decoupling in *Xpo7* HET or KO mice, and in fact induced a trend toward gene-dose-dependent increased coupling in most brain regions (Fig. 3h). These data reflect a marked loss of the expected hemodynamic coupling response to stress in *Xpo7* mice, despite equal or increased behavioral displays of acute stress. We hypothesized that cellular responses to stress would be similarly blunted, in particular stress-induced transcription, because glucocorticoid signaling acts directly through gene regulation.

### Inadequate transcriptional response to stress in vivo across schizophrenia risk strains

We next asked how the mutants responded to the confinement stress challenge at the molecular level, profiling the prefrontal cortex of naive and stressed mice of all four strains by snRNA-seq (n = 4-8 per genotype/condition, 116 mice total, including both sexes). While the acute stress effect was larger than the genotype effect in either state, we observed a striking consistent difference in the magnitude of the stress response itself: across mutant genotypes and cell populations, the transcriptional response to stress was persistently compressed. We quantified this compressed response through three orthogonal approaches.

First, we modeled genotype-by-environment interactions genome-wide, asking which genes respond differently to stress based on genotype, regardless of baseline expression differences. This identified dozens of interaction genes per mutant, which we grouped into three categories: genes for which 1) there is a WT stress response, and the mutant stress response is compressed or reversed, 2) there is a WT stress response, and the mutant stress response is exaggerated, or 3) the mutant has a novel stress response that is not observed in WT (Fig. 4a,b). Blunted genes (category 1) were the most common, accounting for 44.7-85.4% of interaction genes per mutant, whereas exaggerated genes (category 2) were rare, accounting for 2.7-11.0% of interaction genes per mutant.

**Figure 4:**
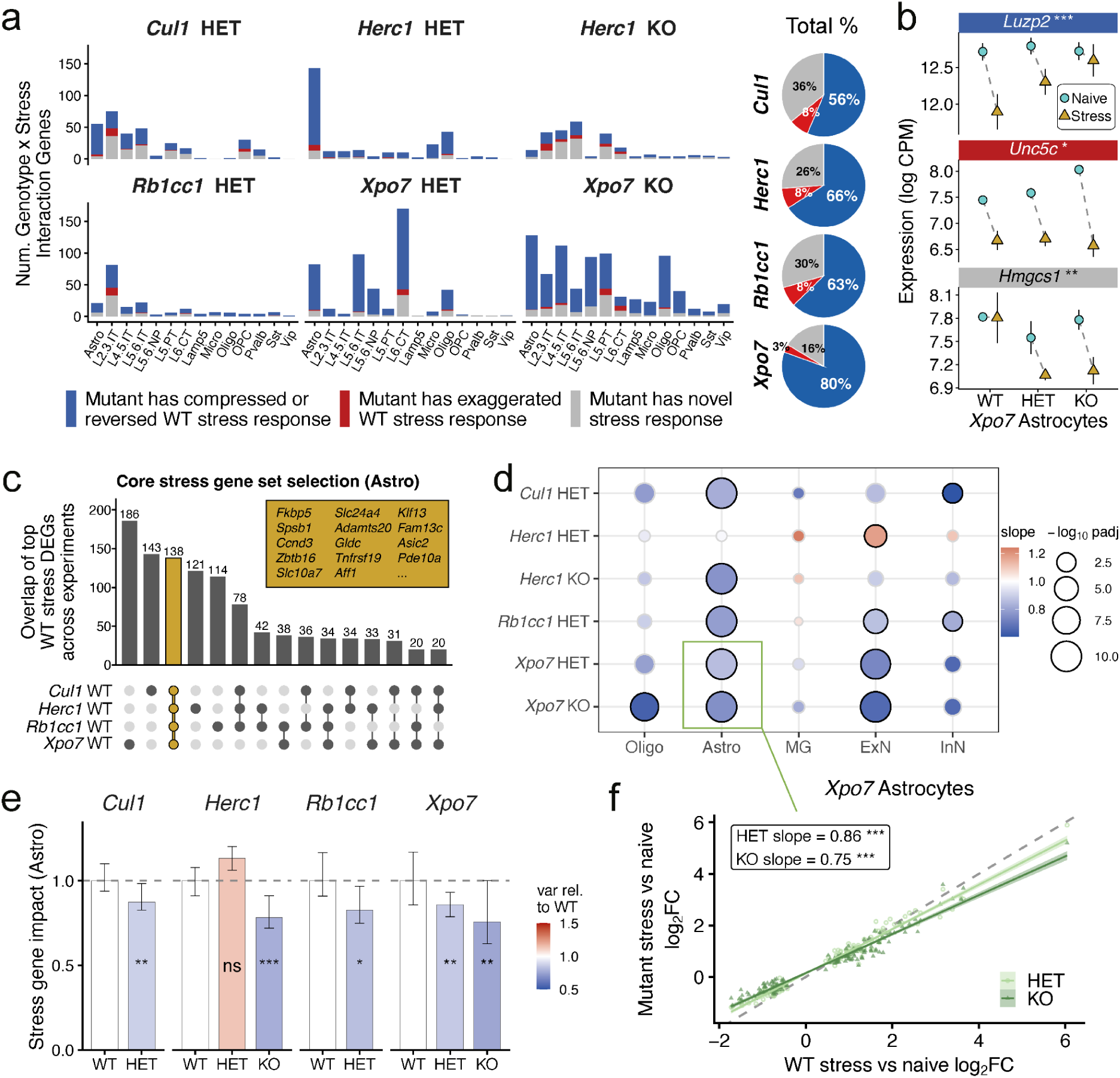
Inadequate transcriptional stress response across risk strains. a) Interaction term genes (FDR < 0.05 & |log2FC| > 0.5) from snRNA-seq per cell type per strain, colored by category (n = 4-8 mice per group). The pie charts (right) show the total aggregated interaction genes across cell types per strain (including both HET and KO for *Herc1* and *Xpo7*), annotated by category percentages. b) Pseudobulk astrocyte expression (mean ± SE) of representative *Xpo7* genotype-stress interaction genes. P-values are from the genotype x stress interaction term in the genome-wide differential gene expression model, representing three categories of mutant-stress interaction patterns. c) Upset plot showing core stress gene set selection for astrocytes as the overlap of consistent stress-affected genes across WT experiment replicates from different experiments, with some of the top genes listed in the yellow box. d) Bubble plot of mutant-vs-WT stress-response slopes (core stress gene sets) across cell classes; dot color scales with slope (diverging from 1) and dot size scales with −log10(p_adj_). Dots are outlined in black if slope significantly deviates from 1 (p_adj_ < 0.01), the correlation is significant (pearson p_adj_ < 0.01), and the interpretation holds when the dependent and independent variables are switched (see methods). e) Cross-strain comparison of astrocyte core-gene-set stress-response impact (TRADE) by genotype and strain. Error bars show min-to-max range of a leave-one-mouse-out (jackknife) resampling of the gene-set impact estimate. Significance for risk vs. WT is shown for a competitive gene-set rotation test (mroast, limma) on the astrocyte core stress gene set. f) Astrocyte core-gene stress vs. naive log2FoldChanges in Xpo7 HET/KO vs. WT with linear fits and 95% CI shading; both mutant slopes are significantly <1 (dashed identity line). e,f) *** p<0.001, ** p<0.01, * p<0.05, ns otherwise.

Because interaction gene modeling could be biased by peculiarities endemic to the WT littermate data from a specific experiment, we sought to define a generalizable definition of the typical WT stress response against which to compare mutant effects. We defined “core stress genes” (Supplementary Table 2) for each cell class as the reproducible stress-responsive genes across multiple separate WT cohorts (Fig. 4c, Methods) and regressed their stress-induced fold changes in each mutant against those of WT littermates. Fold changes were well correlated between genotypes, but the slope of these relationships was consistently below the identity line for all strains in individual cell types (slope < 1), indicating that genes often responded in the same direction, but with a response of smaller magnitude (Fig. 4d). In *Xpo7* astrocytes, for example, the slope was 0.86 in HET and 0.75 in KO mice (Fig. 4f).

Astrocytes were the most consistently affected cell class, with slopes below 1 in all four strains (*Herc1* HET slope = 0.99 (n.s.), all other slopes = 0.76-0.86, each p_adj_ < 5e-17). The blunting persisted under two alternative definitions of the core gene set, with *Xpo7* and *Rb1cc1* both reaching significance under all three (Extended Data Fig. 6a,b). Conversely, this analysis showed no blunting or exaggeration between different WT experimental batches within-strain, demonstrating general stability in the metric (Extended Data Fig. 6c).

In a complementary approach, we estimated the overall impact of stress in astrocytes with TRADE^33^, this time restricting to the gene set-specific impact on the core stress genes. Gene set impact was reduced to 78-86% of WT in every mutant genotype except *Herc1* HET, and leave-one-out bootstrapping among mice confirmed that this was a consistent genotype-driven effect (Fig. 4e, Extended Data Fig. 6d). Because stress *in vivo* engages many signals at once and we detected no difference between mutant and WT glucocorticoid levels in mice (*Xpo7*; Extended Data Fig. 3c), we next asked whether the hormone alone could reproduce it.

### Cell-autonomous glucocorticoid signaling deficits in mutant astrocytes

Our *in vivo* data from the mutant strains identified astrocytes as manifesting the strongest and most robust transcriptional defects to acute stress. To identify the signal involved, and to test whether the observed deficit is intrinsic to the affected cells, we modeled the acute stress challenge by applying its principal hormone, hydrocortisone (CORT), to isolated primary forebrain astrocytes from the four mutant strains and their WT littermates. In WT astrocyte snRNA-seq, cortisol treatment reproduced key aspects of the *in vivo* astrocyte stress response (r=0.63; Fig. 5a), including upregulation of the canonical markers *Fkbp5, Adamts20,* and *Zbtb16*. Moreover, astrocyte cultures were at least 90% pure, with slight contributions from oligodendrocyte lineages (3.5%), microglia (0.4%) and fibroblasts (0.5%), quantified by snRNA-seq (Extended Data Fig. 7a,b) supported by immunostaining (Extended Data Fig. 7c,d). Given the high cell homogeneity, we employed bulk RNA sequencing to assess mutant-specific CORT responses at scale (343 libraries from 99 cell lines; Supplementary Table 8, Extended Data Fig. 8a).

**Figure 5:**
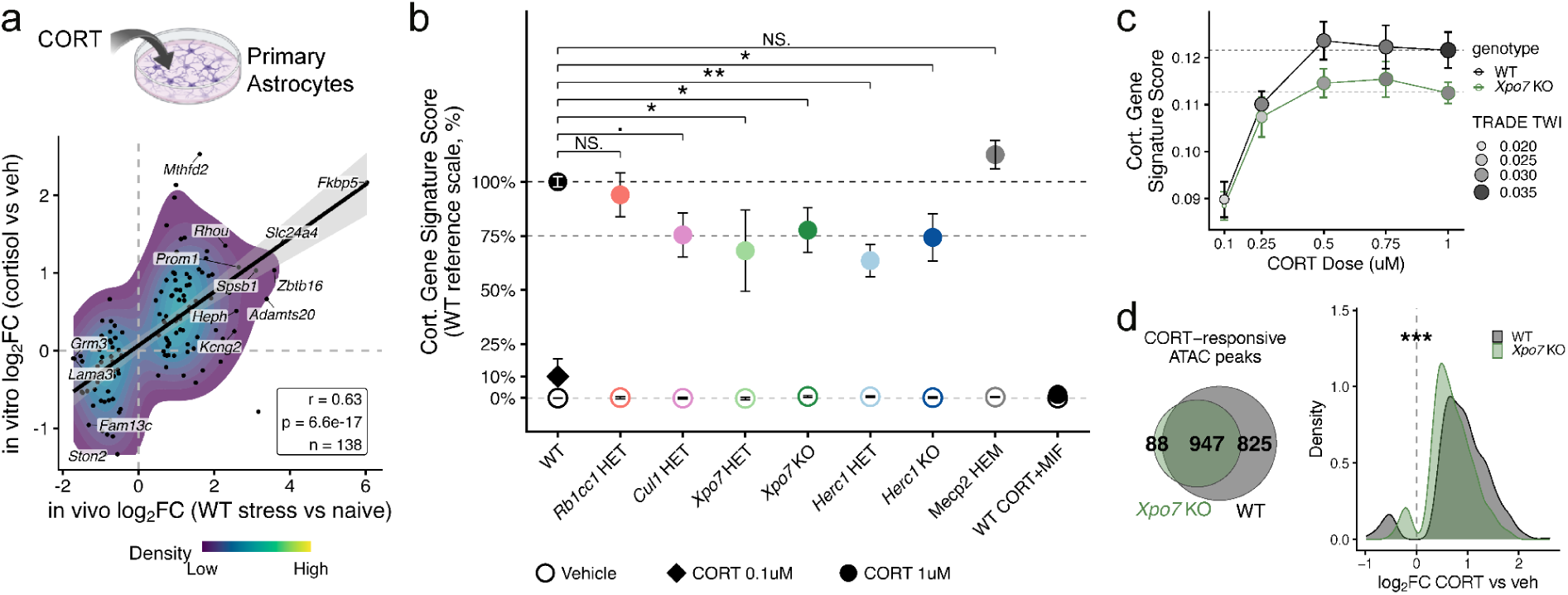
Cell autonomous deficit in transcriptional response to cortisol in cultured astrocytes across risk strains. a) Comparison of *in vivo* stress response and *in vitro* cortisol response in WT astrocytes for core *in vivo* stress genes from Figure 4. The plot space is colored by point density and the linear fit is shown by the black line with 95% CI shading. b) CORT-responsive gene signature scores per sample are summarized with mean ± SE per group and p-value significance of the genotype effect from a linear mixed model including experiment round and RNA extraction batch as random effects. N = 5–14 samples per mutant group (4–13 distinct donor lines) compared with 47 pooled WT samples (37 donor lines). c) Replication experiment for *Xpo7* KO and littermate WT astrocyte cultures across cortisol doses. Points represent mean ± SE across four cultures per genotype from distinct donors. Point size and color indicate TRADE transcriptome-wide impact for the comparison to within-genotype vehicle condition. d) Left: Venn diagram of significant (FDR < 0.01) cortisol-responsive ATAC-seq peaks between genotypes. Right: Distributions of log2 fold changes for 825 WT-only significant cortisol-responsive peaks with Wilcoxon significance test between genotypes. All panels *** p<0.001, ** p<0.01, * p<0.05,. p<0.2.

To assess the hypothesis of mutant transcriptional compression, we computed a rank-based CORT signature score on 126 bulk core genes per sample, including treatment wells and paired vehicle control wells cultured side-by-side (Supplementary Table 8). This score was dose-dependent, reliably discriminating between WT astrocytes treated for two hours with vehicle (0.008% EtOH solvent), 0.1µM CORT, or 1µM CORT (Fig. 5b,c), and the score increase was ablated by the GR antagonist mifepristone (Fig. 5b). HET and KO astrocytes from *Herc1* and *Xpo7* mutants showed significantly attenuated scores at 1µM cortisol (Fig. 5b), and *Cul1* astrocytes had a similar magnitude of blunting but did not meet statistical significance. Affected genotypes were quantified at 63.5-77.6% WT strength (Fig. 5b), within range of the *in vivo* deficit magnitude estimates (Fig. 4d; affected genotypes 0.75-0.86). To determine whether this deficit was a common generic consequence of perturbing a neurological disorder risk gene, we evaluated astrocytes lacking *Mecp2*, the gene mutated in Rett syndrome^37^. Unlike *Herc1* and *Xpo7*, *Mecp2* mutant astrocytes showed no difference in cortisol response magnitude compared to WT controls (Fig. 5b).

In an independent dose-response experiment, *Xpo7* KO astrocytes nearly matched WT at low doses but plateaued below them from 0.5 µM upward, by both CORT gene signature score and TRADE TWI (Fig. 5c). The compressed *Xpo7* transcriptional response to glucocorticoids was reproducible under a separate agonist, dexamethasone (Extended Data Fig. 8b). Remarkably, despite the differences in paradigm and readout, when CORT-treated cultured astrocytes were scored with the *in vivo* core gene set instead, all mutant genotypes again scored lower than WT astrocytes, with *Herc1* HET and KO astrocytes reaching individual genotype significance (Extended Data Fig. 8c). Altogether, these findings establish that the observed deficit lies in the response to glucocorticoids themselves, that it is intrinsic to astrocytes in at least two of the four strains, and that it can be studied in a scalable culture model.

### Dampened chromatin responses in Xpo7-deficient astrocytes

Because the *Xpo7* glucocorticoid response deficit (Fig. 4d-f) could be reproduced in culture using hormonal treatment with consistent effect across both heterozygous and homozygous genotypes (Fig. 5b), we could ask *in vitro* where in the response the deficit arises. Since glucocorticoid receptors act in part by remodeling chromatin widely across the genome, we quantified chromatin accessibility before and after cortisol treatment. Indeed, chromatin accessibility, reflecting potential promoter and enhancer activity, was less responsive to cortisol treatment in *Xpo7* KO astrocytes compared to WT controls, exhibiting changes that were about 80% as large as in WT (slope=0.82; Extended Data Fig. 9a-c, Supplementary Table 8). The mutants exhibited fewer differentially accessible peaks following cortisol exposure and a broadly shrunken distribution of fold changes for 825 WT-only cortisol-responsive peaks (wilcoxon p < 0.001; Fig. 5d). While WT cortisol-responsive open chromatin sites were strongly enriched for expected nuclear receptor motifs (e.g. GR), a small set of sites responded only in the mutant, and these were enriched for AP-1 (Jun/Fos) motifs (Extended Data Fig. 9g). Chromatin in *Xpo7* KO astrocytes also responded less to the HDAC inhibitor SAHA (slope = 0.9; Extended Data Fig. 9d-f), with mutant-specific sites similarly enriched for AP-1 motifs (Extended Data Fig. 9h, Supplementary Table 8). These results point towards a more general deficit in stimulus-evoked chromatin responsiveness in *Xpo7* astrocytes, rather than a *trans* defect within the glucocorticoid receptors specifically. We therefore looked for upstream molecular differences broad enough to affect multiple stimuli, using unbiased proteomics of the *Xpo7* cortex.

### O-GlcNAc dysregulation and hyperactive glutamate uptake in Xpo7 astrocytes

Quantitative proteomics of the *Xpo7* mutant cortex revealed that the most significantly overexpressed protein was O-GlcNAcase (OGA) (Fig. 6a, Extended Data Figure 5c), prompting us to investigate O-GlcNAcylation as one potential underlying mechanism for stress interaction vulnerabilities in *Xpo7* risk astrocytes. O-GlcNAcylation–a post-translational modification previously implicated in stress susceptibility and psychiatric risk^38,39^–is controlled by two enzymes: O-GlcNAc transferase (OGT) that deposits O-GlcNAc onto proteins, and OGA that removes it^40^. XPO7 is known to interact with this system by importing OGA to the nucleus and exporting the GlcNAc kinase NAGK^41^. Correspondingly, protein O-GlcNAcylation levels were globally decreased (Fig. 6b), and both OGA overexpression and reduced O-GlcNAcylation were also detected in cultured *Xpo7* KO astrocytes (Fig. 6c,d).

**Figure 6:**
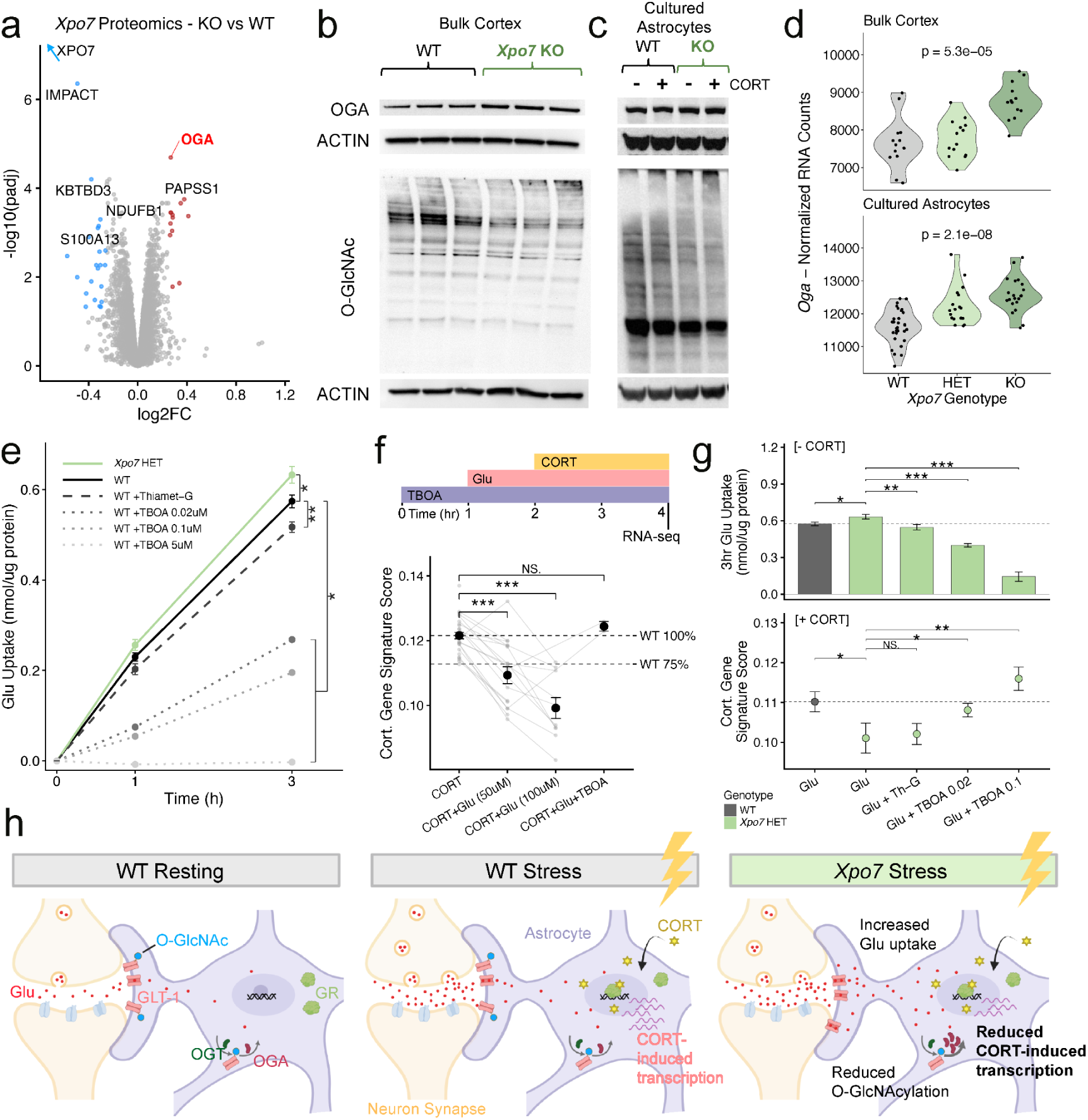
Increased O-GlcNAc and glutamate sensitivity underlie dampened transcriptional response to cortisol in *Xpo7* astrocytes. a) Volcano plot summarizing differentially expressed proteins in *Xpo7* KO cortex (n = 6 WT and 6 KO mice). b-c) Western blot validation of OGA overexpression and decreased O-GlcNAcylation in naive bulk cortical tissue and cultured astrocytes. d) Gene expression of *Oga* in *Xpo7* bulk cortex or cultured astrocytes by genotype; p-values represent the linear mixed model: Oga ∼ genotype dosage + (1 | batch), single Wald p. e) Time-course glutamate uptake assay results (ELISA) for *Xpo7* HET or WT astrocytes with or without treatments. N = 3-13 distinct donor cultures per group; p-values represent Welch’s t-test for HET vs. WT and paired t-tests for Th-G and pooled TBOA across donors. f) Cortisol gene set signature score (response strength) in WT astrocytes with glutamate modulation. The dashed lines represent the same WT control quantiles defined in Fig. 5b. Faint grey lines connect within-experiment controls from the same donor cell lines and significance was computed using a linear mixed model including donor and batch as random effects. Treatment timelines are shown in the upper schematic. g) Glutamate uptake (top) and cortisol gene-signature score (bottom) in cortisol-treated astrocytes with glutamate (Glu), after Thiamet-G (Th-G) or TBOA treatment. n = 4–28 observations per group from 4–17 independent donor lines, except TBOA 0.1 HET in the uptake panel (n = 2 observations from 1 donor line). Mean ± SE is shown along with permutation p-values for HET vs. WT or p-values from a linear mixed model including donor as a random effect for HET vs. HET comparisons. h) Illustrative summary of O-GlcNAc, glutamate, and cortisol systems at the synapse under stress conditions and with *Xpo7* knockdown. All panels *** p<0.001, ** p<0.01, * p<0.05.

Of the many proteins modified by O-GlcNAc, Glutamate Transporter 1 (GLT-1), the main conduit of glutamate uptake in astrocytes, is particularly central to astrocyte physiology. The activity of GLT-1 is affected by O-GlcNAc such that increased O-GlcNAcylation causes decreased glutamate uptake and vice versa^38^. We first validated this relationship in WT astrocytes, demonstrating that pharmacological inhibition of OGA with Thiamet-G (Extended Data Fig. 8d), or direct GLT-1 inhibition (TBOA), dose-dependently restricted glutamate uptake (Fig. 6e). Given that *Xpo7* knockout lowers O-GlcNAcylation levels overall, we hypothesized that *Xpo7* KO astrocytes would show increased glutamate uptake at baseline. Indeed, over 3-hours, *Xpo7* astrocytes took up 10.1% more glutamate than WT astrocytes on average (p = 0.02; Fig. 6e, Extended Data Fig. 8f). This hyperactive uptake was specific to *Xpo7*; astrocytes from the other three mutant strains did not significantly differ from WT (Extended Data Fig. 8e).

### Restricting glutamate clearance rescues cortisol responsiveness in Xpo7 astrocytes

Because glutamate clearance leads to strong metabolic and transcriptional shifts in astrocytes^42^, we first asked how acute glutamate treatment (1 hr, 100µM) alters the astrocyte transcriptome. Glutamate and cortisol both upregulated genes within the glutamate-glutamine recycling pathway–such as glutamine synthetase (*Glul*; glutamate logFC = 0.16 and p_adj_ = 0.026; cortisol logFC = 0.94 and p_adj_ = 5.5e-17)–but genome-wide, the two signatures overlapped modestly (73 shared significant genes, 320 glutamate-specific, 1816 CORT-specific; hypergeometric p = 0.0022), and their global fold changes were uncorrelated (rho = −0.026, p = 0.83), indicating largely distinct transcriptional responses. Notably, glutamate exposure–but not cortisol–acutely downregulated several SCHEMA risk genes, most prominently *Xpo7* itself (Extended Data Fig. 8g,h).

We then asked whether glutamate modulates glucocorticoid signaling. In WT astrocytes, glutamate pretreatment dose-dependently weakened the subsequent cortisol response and 50µM glutamate phenocopied the effect observed in the risk gene knockouts by reducing the CORT gene signature score to ∼75% strength (Fig. 6f). Blocking glutamate uptake with TBOA abolished glutamate’s effect on the CORT gene signature score (Fig. 6f). Broadly across *Xpo7* cell lines and treatments, glutamate uptake and cortisol signature score were negatively correlated (r = −0.43, p = 0.014, n = 33), indicating that glutamate uptake inhibits cortisol-induced gene expression.

Finally, we tested whether this relationship could be used to correct the *Xpo7* deficit in cortisol gene signaling. Restricting glutamate uptake to below WT levels with TBOA restored the transcriptional response of *Xpo7* HET astrocytes to WT levels (Fig. 6g). Thiamet-G, which raises O-GlcNAc globally (Extended Data Fig. 8d), returned glutamate uptake to within the WT range but did not restore the transcriptional response; overall, the degree of rescue tracked the degree to which glutamate uptake was suppressed. Together, these data support a model in which reduced O-GlcNAcylation in *Xpo7* mutant astrocytes increases GLT-1-mediated glutamate uptake, which constrains the transcriptional response to cortisol (Fig. 6h). Pharmacological modulation of the response indicates that the deficit reflects a dynamic, reversible state rather than a fixed feature of mutant cells.

## Discussion

In this study, we identified a defined, disease-relevant challenge that exposed a shared deficit in multiple genetic models of schizophrenia risk. Namely, knockouts of *Cul1*, *Herc1*, *Rb1cc1*, and *Xpo7*—which showed only subtle overlapping changes at rest—all mounted a weaker transcriptional response to acute stress in the prefrontal cortex, with astrocytes manifesting the largest defect. Crucially, primary astrocytic culture defined this response deficit as cell-intrinsic in *Herc1* and *Xpo7* strains, suggesting these mutations alter cellular glucocorticoid response set points.

The use of the stress challenge was important in two ways. First, it made the shared deficit easier to detect: unperturbed animals occupy a range of internal states that vary with circadian phase, feeding, and arousal, such that small genotypic effects easily go undetected. A strong, stereotyped stimulus overrides such variation, aligning every animal to a common physiological state. Second, the application of a specific challenge made the phenotype interpretable as a dynamic response failure during acute stress, specifically transcriptional response compression.

Transcriptional stress sensitivity has been linked to physiological outcomes in people. Functional genetic risk scores for transcriptional sensitivity to glucocorticoids derived from state expression quantitative trait loci (state-eQTL) analysis or massively parallel reporter assays (MPRA) contain significant overlap with psychiatric risk, specifically schizophrenia and major depressive disorder^43,44^. These scores were associated with individual differences during a stress task including cortisol levels, neural activity in the amygdala and hippocampus, initial startle response, and startle habituation^43–45^. Our results suggest that glucocorticoid response, and therefore downstream physiological consequences, can be affected not just through common genetic variation, but also by single protein truncating variants including those in four schizophrenia risk genes.

Blunted transcriptional stress response as an endophenotype of schizophrenia may impose long term consequences for allostatic load^46,47^. The most direct danger of a blunted transcriptional response to glucocorticoids is immune dysregulation. A typical GR response acutely upregulates anti-inflammatory genes and downregulates pro-inflammatory pathways including NF-κB^48,49^. Failure of the body’s main “off switch” for inflammation leads to chronic low-grade inflammation and elevated cytokines in the brain, contributing to sickness behavior and psychopathology^50^. This state of glucocorticoid desensitization has been primarily discussed as a consequence of altered glucocorticoid production or decreased receptor expression. Our work demonstrates cell-intrinsic blunted stress response as a consequence of schizophrenia risk gene knockout through an independent mechanism.

We identified glutamate as a key modulator of the acute stress transcriptional response and a driver of abnormal stress dynamics in *Xpo7* knockout astrocytes even in the absence of neurons. Glutamate and glucocorticoid signaling are strongly interconnected biologically. Acute stress evokes excitatory neurotransmission in the prefrontal cortex^51^ and initiates long-term potentiation of glutamatergic transmission in pyramidal neurons via GR activity^52^. While rapid glutamate release is essential for coping with acute stress, chronic dysregulation of glutamate clearance and receptor function contributes to stress-related neuropsychiatric disorders^53^. The glutamate hypothesis of schizophrenia, supported by human genetics, rodent models, and pharmacology, nominates hypoactive glutamatergic signaling via N-methyl-D-aspartate (NMDA) receptors as a core disease mechanism^5,8,54,55^. Modern insights link glutamate, dopamine, and inflammation mechanisms of schizophrenia, all of which are influenced by stress^56,57^. Notably, *XPO7* loss of function in human iPSC-derived glutamatergic neurons was recently shown to increase Na+ channel availability and intrinsic excitability while reducing synapse density, excitatory synaptic protein levels, and network synchrony^58^, indicating that *XPO7* deficiency directly perturbs glutamatergic neuron function. Our work extends these neuron-intrinsic findings by showing how glutamate-related deficits may also arise from, and participate in, maladaptive stress responses in *Xpo7* astrocytes.

Though our results do not suggest that glutamate handling in astrocytes is a common underlying mechanism across all mutant genotypes, the consistency of inadequate stress response and the ability to modulate it through multiple pathways (glutamate, O-GlcNAc) makes this an attractive metric for therapeutic investigation. In fact, the efficacy of existing therapies for some cases may be explained in part through related mechanisms. The atypical antipsychotic clozapine is known to reduce glutamate uptake in astrocytes through reducing the expression of GLT-1^59,60^, which would be expected to enhance cortisol response strength. An emerging novel adjunctive therapeutic evenamide targets long term stabilization of glutamate signaling with promising results in treatment-resistant patients, and is potentially more robust to environmental stressors^61^. Pre-clinical research has suggested O-GlcNAc, HDACi, and FKBP5 agonist therapies for treating depression symptoms, which may potentially be repurposed for treating certain aspects of schizophrenia as well^62–64^.

Schizophrenia symptoms wax and wane across multiple timescales under environmental influences. Vulnerability is therefore a property of state, not only of genotype. Effective psychiatric research and therapeutic strategies must acknowledge the complexities of gene-environment interactions in schizophrenia and work toward flexible solutions that are at least robust across vulnerable states, including stress, or ideally address symptoms with state-aware precision. Our finding that independent risk genes converge on a shared phenotype only under stress suggests that such convergence may be common but hidden at baseline, and that perturbation-based designs offer a powerful and broadly applicable strategy for uncovering it.

## Acknowledgements

We thank lab operations managers Anita Raja and Katelyn Flowers for their administrative support of this work, and Kris Dickson for review of the manuscript. All non-human experiments were supported by the Stanley Family Foundation through the Stanley Center for Psychiatric Research at the Broad Institute of MIT and Harvard. The human explant experiments were supported by Academy of Finland (371176) and European Union (ERC, HUMANE, 101043584 to TM). Views and opinions expressed are however those of the author(s) only and do not necessarily reflect those of the European Union or the European Research Council Executive Agency. Neither the European Union nor the granting authority can be held responsible for them.

## Data and Code availability

Raw and processed sequencing data will be deposited in the NCBI Gene Expression Omnibus (GEO) or dbGaP before publication, and the accession numbers will be provided in the final version of the manuscript. This study did not generate new algorithms or software. All analyses were performed using publicly available software and packages, as detailed in the Methods. Code and plot-ready data are available through github.

## Author Contributions

A.J.L. and E.Z.M. conceived the study. M.T.K. designed and established the transgenic mouse lines. A.J.L., S.F., J.X., R.A.S., T.O., L.B., J.S., N.N., B.D., B.J.S., and V.W. designed and performed the genomics and proteomics experiments. S.F., D.K., and M.T.K. performed mouse behavior experiments. N.W. designed, performed, and analyzed the functional ultrasound experiments with supervision from Z.F. V.L. provided the human brain tissue and A.P. and M.G.B. performed the human tissue treatment experiments under the supervision of T.M. S.F., A.J.L., and J.J. analyzed the MoSeq data with supervision from S.D. A.J.L. analyzed the genomics data. M.S. supervised the proteomics experiments. A.J.L. and E.Z.M. wrote the manuscript with review and editing from all authors. E.Z.M. supervised all aspects of the work.

## Supplementary Information

Supplemental table 1: Mouse metadata & experimental use

Supplemental table 2: Differential gene expression results for mouse snRNA-seq

Supplemental table 3: GSEA enrichment results

Supplemental table 4: Differential gene expression results for human snRNA-seq and snATAC-seq

Supplemental table 5: Differential protein expression results

Supplemental table 6: Differential gene expression results for mouse bulk tissue RNA-seq

Supplemental table 7: MoSeq syllable usage and PCA loadings

Supplemental table 8: Cultured astrocyte metadata, differential gene expression, and accessibility results

Supplemental table 9: Statistical analysis

---

**Extended Data Figure 1:**
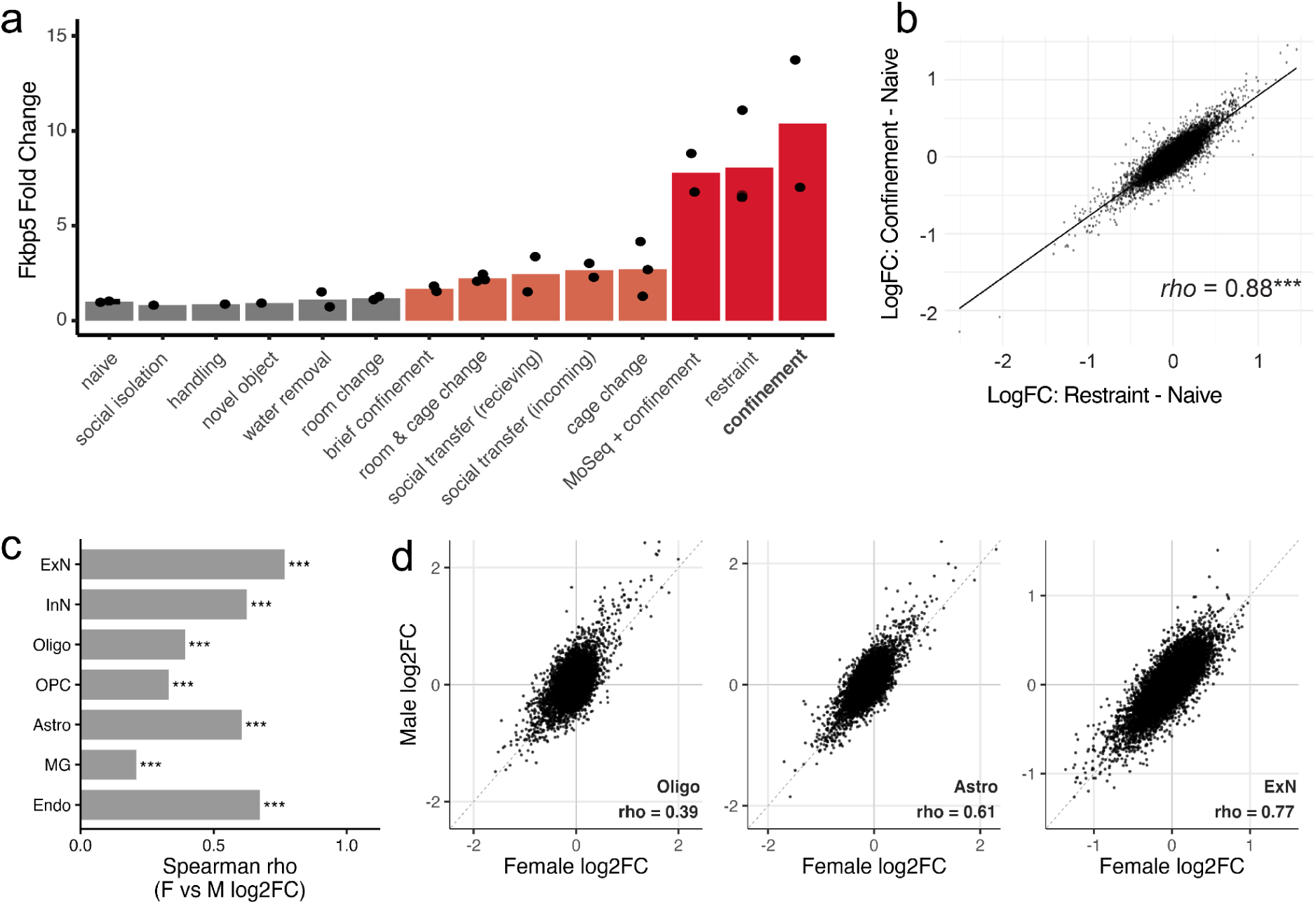
Stress paradigm and sex differences *in vivo*. a) Quantitative PCR (qPCR) of brain *Fkbp5* expression from prefrontal cortex brain tissue across stress and handling perturbations in adult WT mice. b) Log2FoldChange correlation between confinement stress and tube restraint stress in WT layer 2/3 IT excitatory neurons (all genes). c) Spearman correlation values for male vs. female stress effects across all genes from reanalysis of differential gene expression in constraint vs. naive split by sex (n = 3 female naive, 3 female stress, 2 male naive, 3 male stress). d) Scatter plots showing the male vs female correlations for oligodendrocytes, astrocytes, and excitatory neurons (all genes). All panels ***Spearman correlation p < 0.001.

**Extended Data Figure 2:**
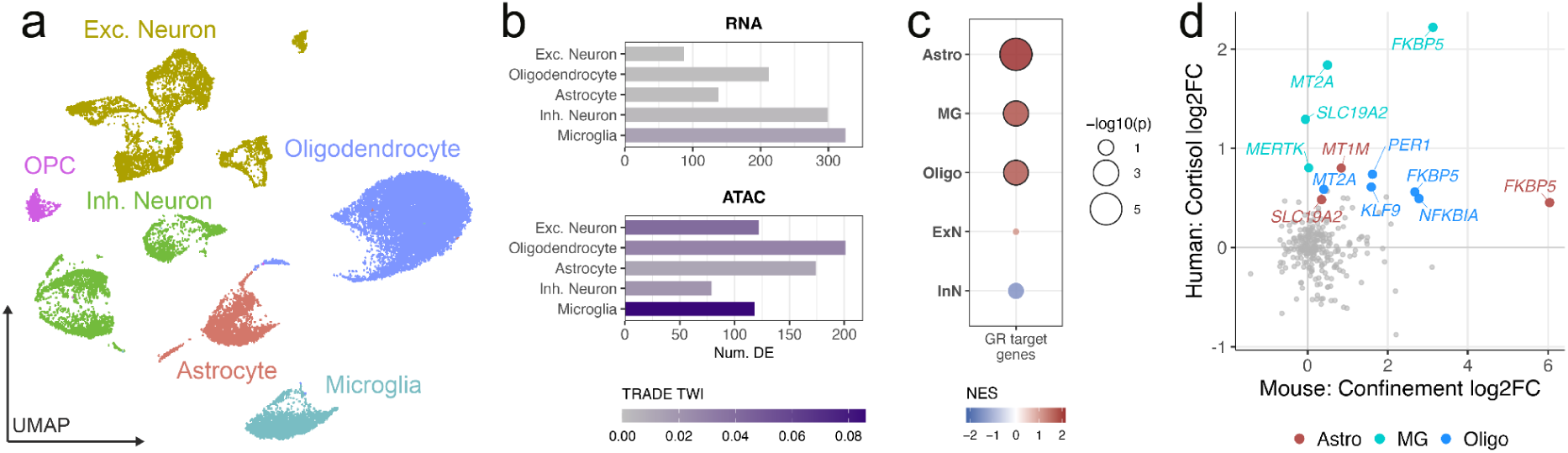
Extended cortisol response validation in *ex vivo* human brain tissue. a) UMAP of recovered nuclei, clustered by cell class. b) Numbers of differentially expressed genes (p < 0.05) and differentially accessible chromatin sites (p_adj_ < 0.05) in response to cortisol treatment per cell class. Bar color scales with TRADE transcriptome-wide impact score. c) GSEA enrichment for GR target genes; color represents normalized enrichment score (NES) where red means enrichment among cortisol-upregulated genes and blue means enrichment among cortisol-downregulated genes, size corresponds to −log10(p), and a black outline signifies p_adj_ < 0.05. d) Overlay scatter plot of GR target gene expression per cell class between human cortisol treatment and mouse confinement stress (log2 fold changes treatment - naive). Cortisol-responsive genes from human tissue (p < 0.01) are highlighted in color and grouped by cell class.

**Extended Data Figure 3:**
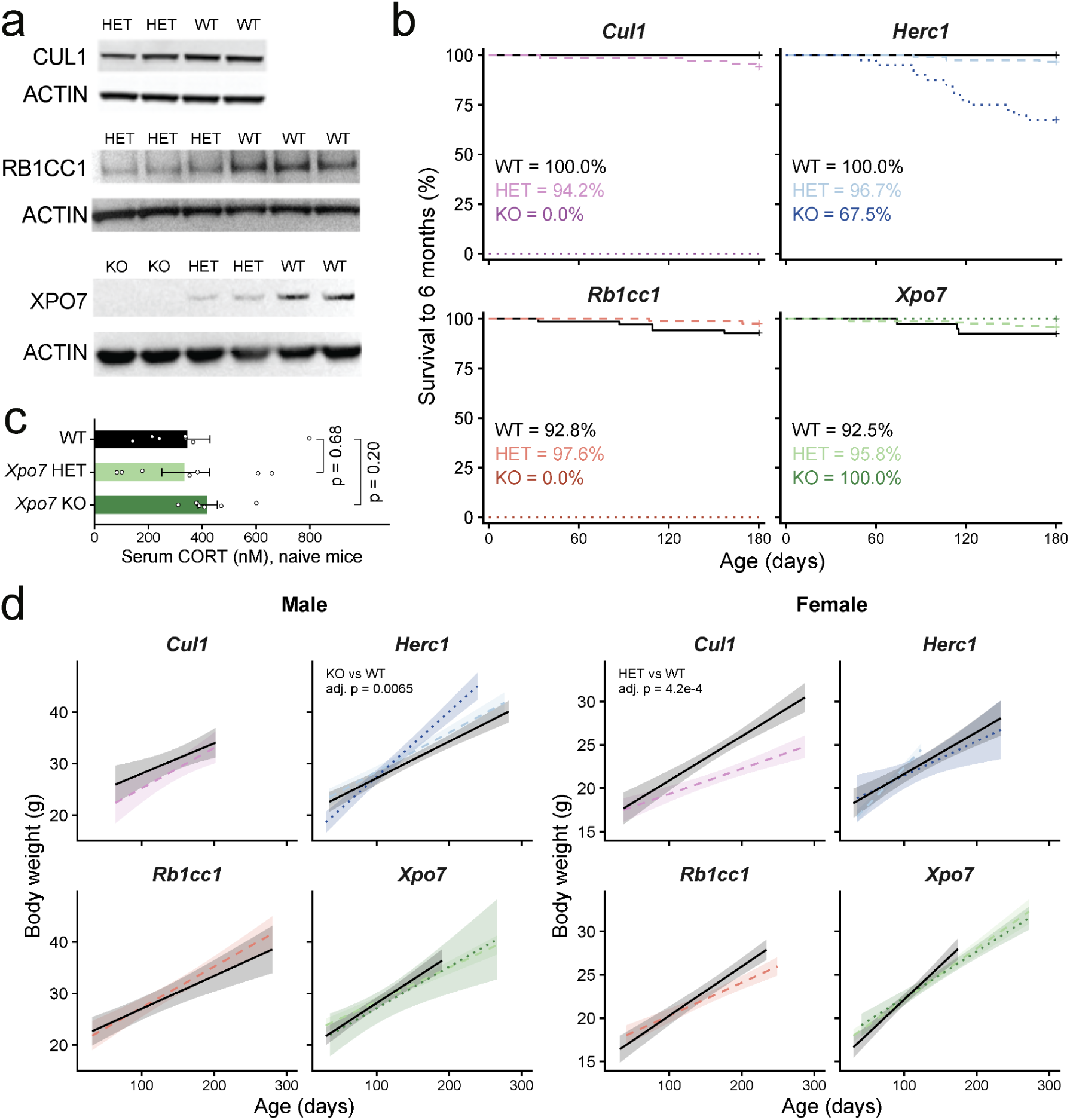
Additional phenotypes of schizophrenia risk gene knockout mice. a) Western blot validation of protein knockdown from cortical lysates. b) Six-month survival curves across strains including spontaneous deaths and humane euthanasias; n = 147-245 mice per strain. c) Serum corticosterone levels of naive *Xpo7* mutant mice assessed with ELISA. The bars show mean ± SE and the individual-level data are overlaid as faint points. d) Body weight by age for male (left) and female (right) mice per strain. The lines represent a linear fit for the data per genotype with 90% CIs and are colored with the same group label as in (b). The p-values report the results of a joint F test (Weight ∼ Age x Genotype) and were Benjamini-Hochberg adjusted across all comparisons (non-significant p-values not shown). n = 404 mice in total (*Cul1* 61, *Herc1* 109, *Rb1cc1* 60, *Xpo7* 174; 222 female, 182 male).

**Extended Data Figure 4:**
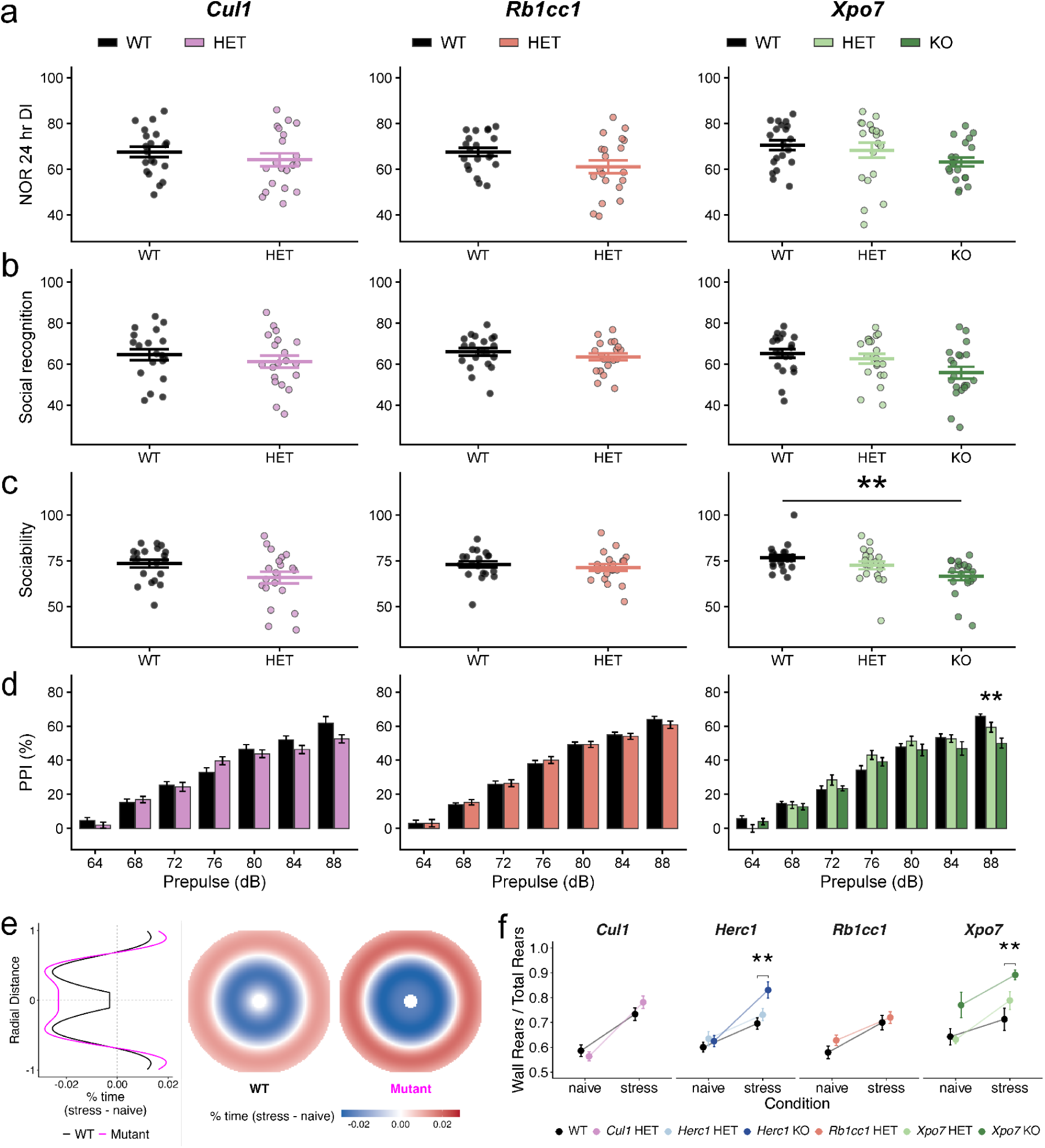
Baseline behavioral phenotypes of schizophrenia risk gene knockout mice. a) 24 hr novel object recognition discrimination index (NOR 24 hr DI), b) social recognition, c) sociability, and d) prepulse inhibition (PPI) across intensities for WT, HET and KO mice per strain (n = 40 Cul1, 40 Rb1cc1 and 60 Xpo7 mice; both sexes). Points are individual mice, with bars showing mean ± SE. Genotype effects were tested vs. WT using linear models with sex as a covariate. P-values were Benjamini–Hochberg adjusted across the tests shown. e) Radially-smoothed spatial occupancy difference (stress − naive) from the arena center, WT vs. all mutant genotypes pooled (“Mutant”). Red = more occupancy during stress, blue = less occupancy during stress. f) Wall rears as a proportion of total rears, naive vs. stress, per strain and genotype. P-values represent t-test vs. within-strain WT; only significant comparisons shown. All panels *p < 0.05, **p < 0.01.

**Extended Data Figure 5:**
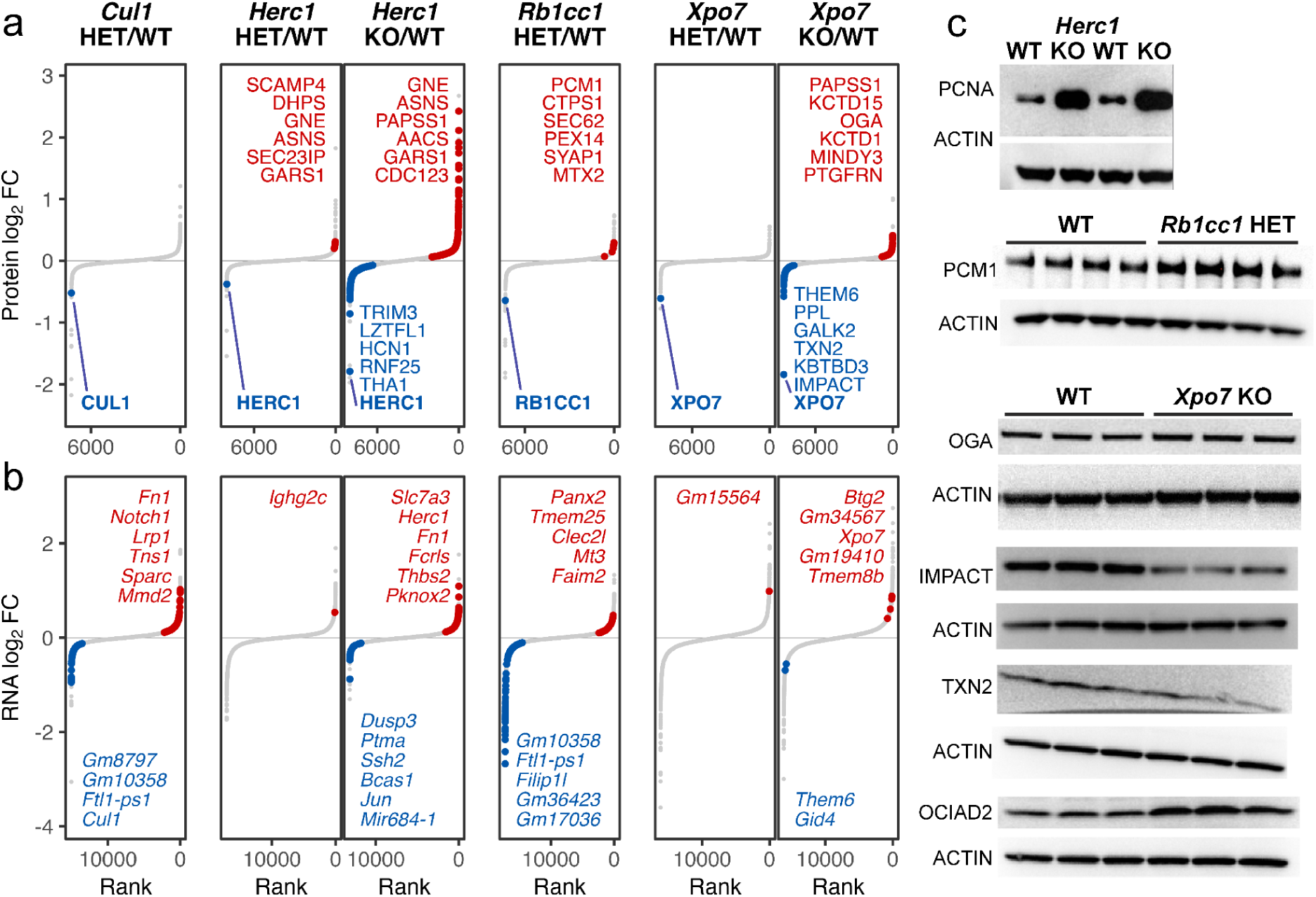
Baseline molecular phenotypes of schizophrenia risk gene knockout mice. a-b) Number of differentially expressed proteins and genes in risk strains compared to within-strain WT littermates from bulk cortical tissue (N = 3-7 mice per genotype) at p_adj_ < 0.01 (a; protein) or p_adj_ < 0.05 (b; RNA). c) Cortical lysate Western blot images for selected differentially expressed proteins in cortical lysates from *Herc1*, *Rb1cc1*, and *Xpo7* mice.

**Extended Data Figure 6:**
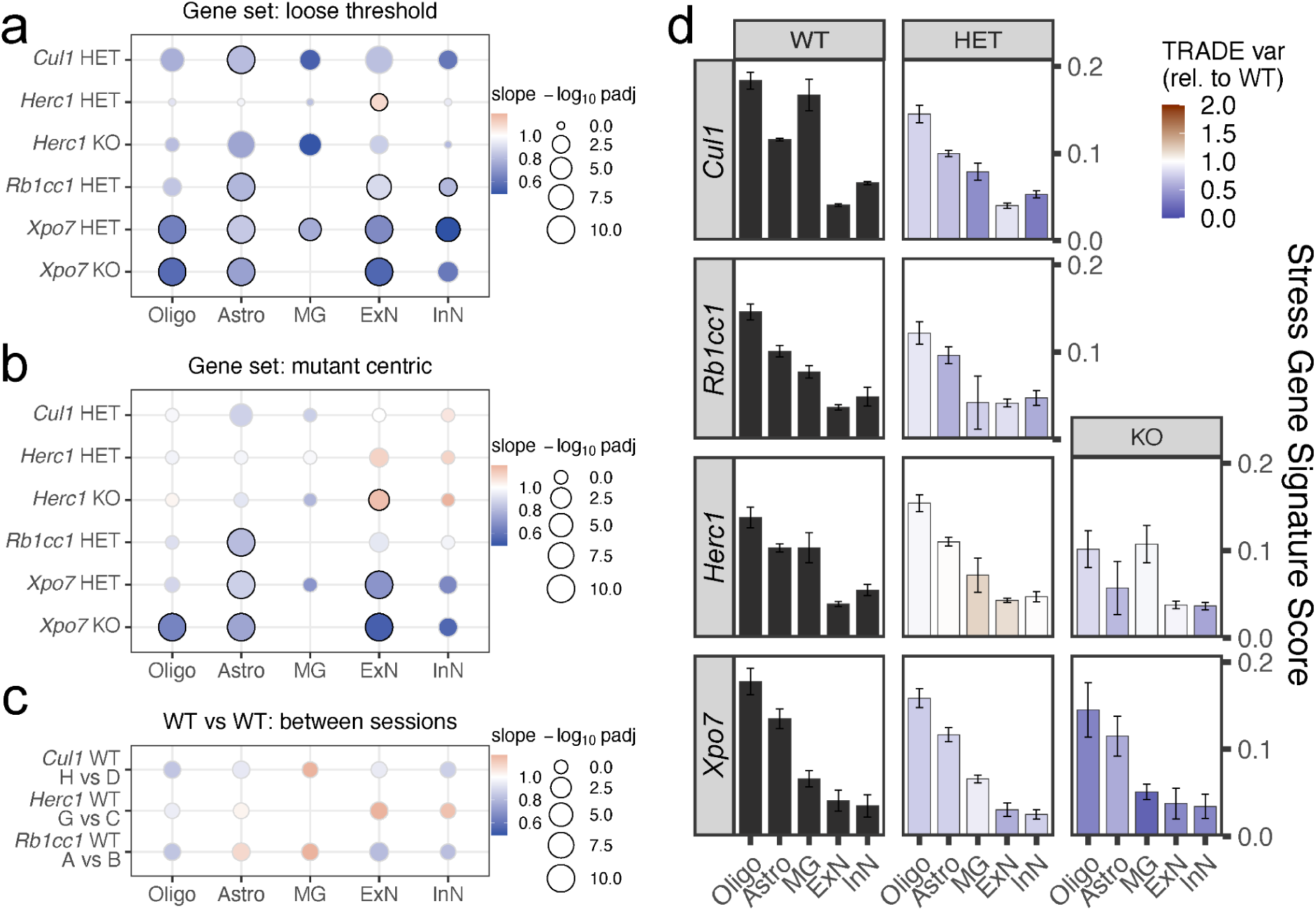
Robustness of the blunted transcriptional stress response *in vivo*. a-b) Bubble plot of mutant-vs-WT stress-response slopes across cell classes as in Fig. 4d with different gene sets; the gene set in a) is the intersection of the top 2000 stress-affected genes per strain in WT mice and the gene set in b) is the intersection of the top 500 stress-affected genes per mutant genotype. Dot color scales with slope (diverging from 1) and dot size scales with −log10(p_adj_). c) The same analysis comparing subgroups of WT mice collected in different sessions, using the core gene sets. d) Stress gene signature scores and TRADE var scores (gene set-specific TWI) for core stress gene sets, as implemented in Fig. 5b-c for *in vitro* analyses. Bars show mean ± SE for individual mouse scores.

**Extended Data Figure 7:**
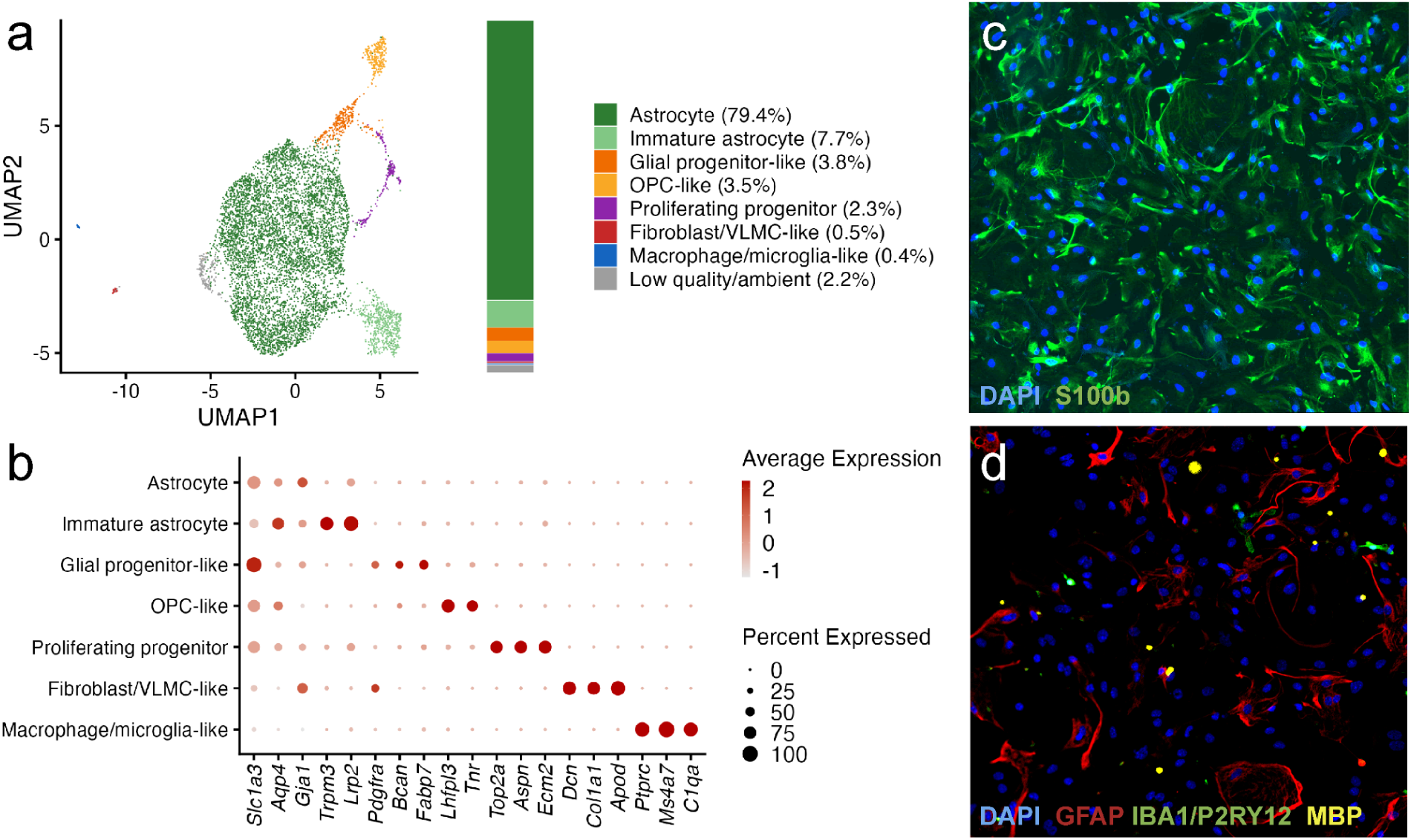
Primary astrocyte culture composition. a) UMAP of snRNA-seq from WT primary astrocyte cultures, colored by cluster annotation and quantified as the percentage of total cells. b) Marker gene expression supporting the cell type annotations in (a). The dot size scales with the percentage of cells in that annotation with non-zero expression and the color scales with average expression per cell. c-d) Antibody staining of PFA-fixed primary cultures for astrocyte markers S100b and GFAP, microglia markers IBA1 and P2RY12, and oligodendrocyte/OPC marker MBP.

**Extended Data Figure 8:**
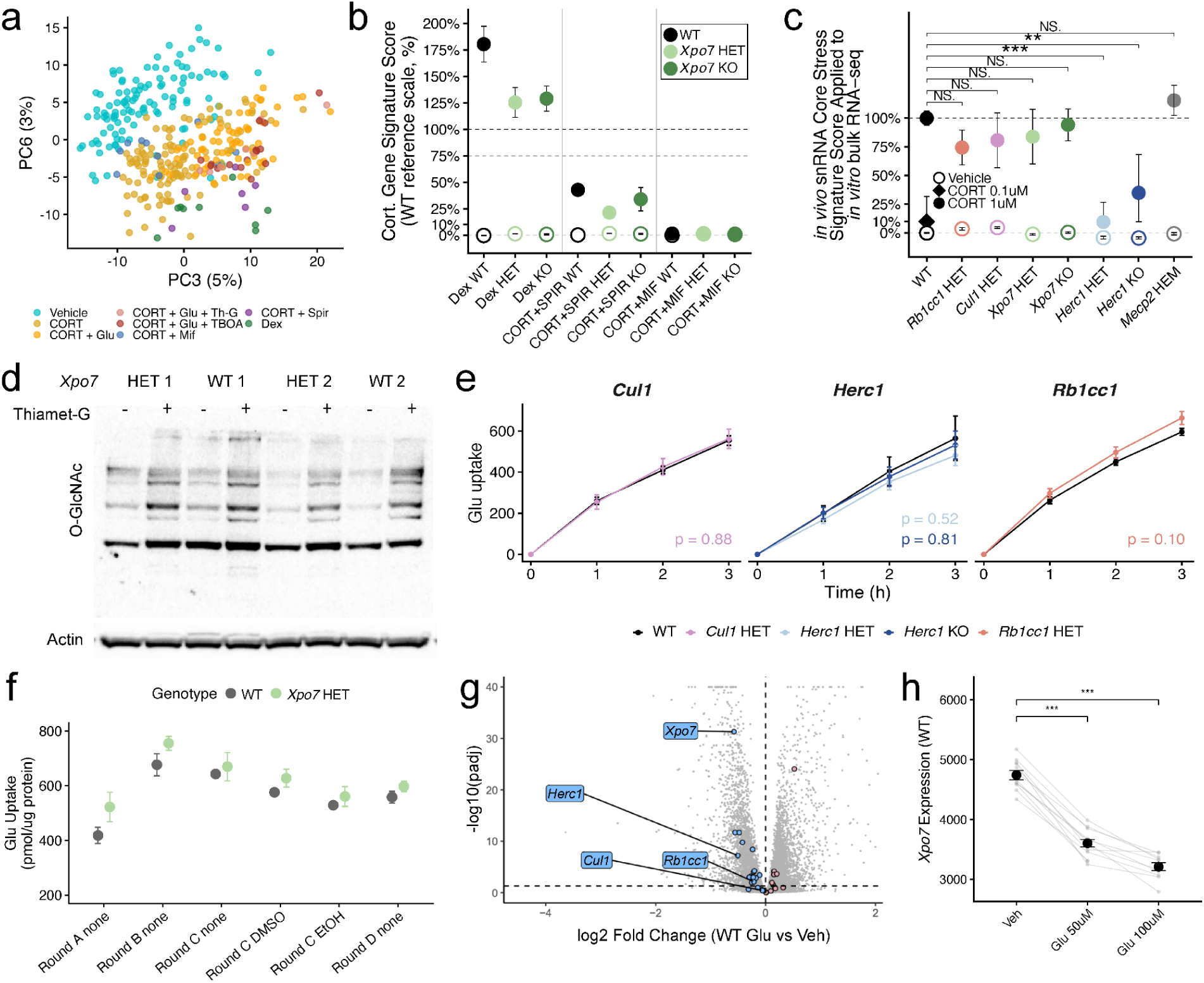
CORT and glutamate responses in cultured astrocytes across genotypes. a) Principal components (PCs) separating CORT and vehicle treatments among all astrocyte RNA-seq libraries. b) CORT-responsive gene signature scores as in Fig. 5b for Xpo7 samples under additional nuclear receptor agonists (Dex = dexamethasone) or antagonists (Spir = spironolactone, Mif = mifepristone). c) CORT-responsive gene signature scores as in Fig. 5b, using the *in vivo*-defined core stress gene set instead of the *in vitro*-defined core CORT gene set. d) Western blot images for functional validation of Thiamet-G induction of O-GlcNAcylation. e) Glutamate uptake in *Cul1*, *Herc1*, and *Rb1cc1* astrocytes (n = 4-7 per group); mean ± SE across timepoints; p-values represent t-test of mutant vs. WT at the 3hr timepoint. f) Glutamate uptake as in Fig. 6e, separated by experimental rounds (glutamate + vehicle treatments only). g) Volcano plot for glutamate treatment vs. vehicle in WT astrocytes. SCHEMA genes are highlighted in color (decreasing = blue; increasing = red). The y-axis −log10(p_adj_) values are capped at 40 for visualization. h) Expression (counts) of the *Xpo7* gene in WT astrocytes treated with glutamate. The main points show mean ± SE and the faint lines connect treatments from the same donor. ***Wilcoxon p < 0.001

**Extended Data Figure 9:**
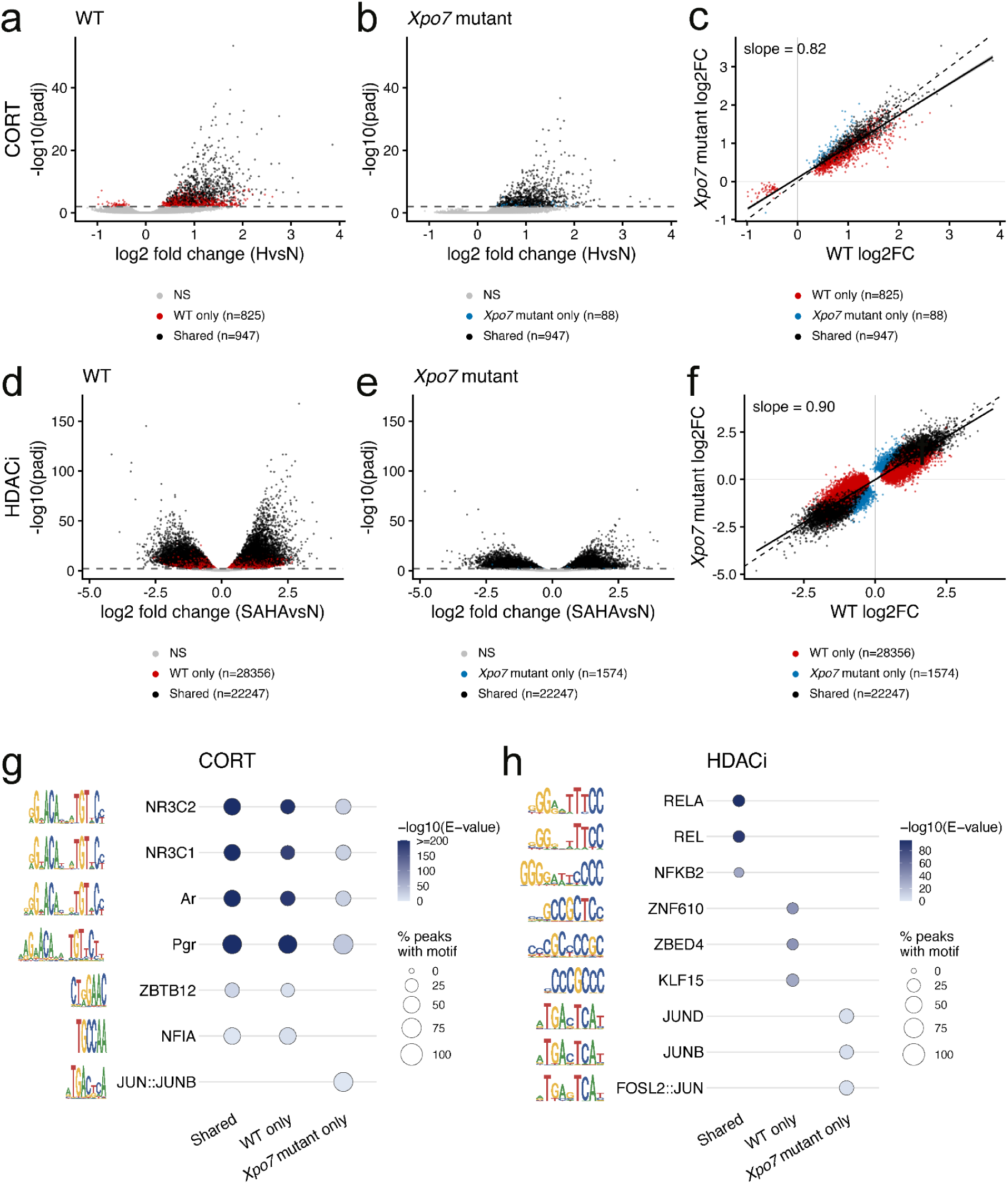
Chromatin accessibility response deficits in *Xpo7* mutant astrocytes. a–c) CORT response; n = 3 cell lines per genotype. d–f, HDACi (SAHA) response; n = 4 cell lines per genotype. a-b,d-e) Volcano plots of differentially accessible ATAC-seq peaks in WT astrocyte cultures (a,d) or *Xpo7* mutant cultures (b,e). The dashed line marks p_adj_ = 0.01. Peaks are colored by whether they are significant (p_adj_ < 0.01) in WT only (red), the mutant only (blue) or both (black); non-significant peaks are grey. c,f) WT (x) vs. mutant (y) log2 fold change for peaks significant in either genotype. The dashed line is the identity line and the solid line is the linear fit with 95% CIs shaded. g-h) CORT response or HDACi response motif enrichment for peak sets in panels a–f. Dot color shows −log10 E-value (CORT capped at 200) and dot size shows the percentage of peaks containing the motif. Motifs shown are the top 5 (CORT) or top 3 (HDACi) per set, with near-duplicate entries for the same factor collapsed. Sequence logos are shown on the left.

**Extended Data Table 1:** Complete blood count results for genotype effects compared to within-strain WT controls.

|  | ***Xpo7* (n=25)** |  | ***Rb1cc1* (n=18)** | ***Herc1* (n=26)** |  | ***Cul1* (n=19)** |
| **Readout** | **HET** | **KO** | **HET** | **HET** | **KO** | **HET** |
|---|---|---|---|---|---|---|
| WBC | 3.25 | 3.62 | -0.881 | 0.504 | -0.389 | -0.0634 |
| NEU | 0.185 | 0.163 | -0.00341 | 0.281 | 0.745 | 0.318 |
| LYM | 3.01 | 3.35 | -0.726 | 0.200 | -1.11 | -0.616 |
| MONO | 0.0190 | 0.0659 | -0.0829 | 0.000858 | -0.0445 | 0.109 |
| EOS | 0.0400 | 0.0336 | -0.0656 | 0.0243 | 0.0198 | 0.121 |
| BAS | -0.0000622 | 0.00122 | -0.00300 | -0.00239 | 0.00370 | 0.00434 |
| NEU % | -1.59 | -1.97 | 0.299 | 1.40 | 7.33 | 2.99 |
| LYM % | 2.58 | 2.80 | 0.739 | -1.01 | -7.59 | -4.93 |
| MONO % | -0.991 | -0.619 | -0.677 | -0.472 | -0.212 | 0.954 |
| EOS % | 0.0251 | -0.191 | -0.347 | 0.0834 | 0.405 | 0.979 |
| BAS % | -0.0230 | -0.0197 | -0.0150 | 0.000767 | 0.0657 | 0.00907 |
| RBC | -0.0416 | -0.0601 | 0.0486 | -0.0260 | 0.161 | -0.530 |
| RDW % | 0.287 | **2.15\*\*\*** | -0.701 | 0.0721 | 1.62 | 0.136 |
| HGB | -0.200 | **-0.729\*** | 0.324 | -0.250 | -0.347 | -0.323 |
| HCT | -0.509 | -1.43 | 0.897 | -0.706 | -1.52 | -1.52 |
| MCV | -0.364 | **-1.23\*** | **0.704\*** | -0.707 | -2.11 | 0.991 |
| MCH | -0.162 | **-0.640\*\*** | 0.325 | -0.253 | -0.532 | 0.572 |
| MCHC | -0.0926 | -0.565 | 0.113 | -0.0543 | 0.418 | 0.492 |
| PLT | 13.3 | -117 | -120 | 66.1 | -22.4 | -196 |
| MPV | 0.127 | 0.0841 | -0.181 | 0.0680 | **0.472\*\*** | 0.146 |

Linear models per readout within strain: readout ~ Sex + Age + Genotype
Coefficients are in the units of each readout
\* padj < 0.05, \*\* padj < 0.005, \*\*\* padj < 0.0005

## Methods

### Mouse husbandry and stress treatment

#### Animal husbandry

Mice were bred and housed in groups with same sex littermates in an AALAC accredited vivarium with a 12hr light-dark cycle and unlimited access to food and water. All animal protocols were approved by the Broad Institute IACUC review board. All in-house behavior experiments and tissue harvests were performed during the active (dark) period between 1-6 hours after lights-off. Some groups were light-shifted from a 7am-7pm light cycle to a 12am-12pm light cycle, with at least one week acclimation prior to experiments.

#### Transgenic mouse generation

Single gene knockout mouse strains were generated through the Harvard Genome Modification core using CRISPR Cas9 editing in C57BL/6J embryos. CRISPR sgRNAs were designed to introduce severe protein truncating mutations analogous to the most severe human PTV identified in SCHEMA^6^: *Cul1* CAUCAGUCCAACCAAGCCCG, *Herc1* GAAUAGCUCCUGGAUCACAG, *Rb1cc1* CAGGUUCUGGUGGUCAAUGG, and *Xpo7* ACAGAUUCUCUAGUUGGGCC. Resulting injected pups were screened for the mutation with realtime PCR. Potential founders were transported to the Broad Institute facilities, underwent whole genome sequencing to ensure there were no substantial off-target effects, and the selected founder (one per strain) was backcrossed with C57BL/6J for at least 8 generations. We have upheld stable breeding colonies of the resulting knockout strains for over five years by breeding HETxHET (*Xpo7*, *Herc1*) or HETxWT (*Cul1*, *Rb1cc1*) with either HET males or HET females. More information about these strains can be found on www.jax.org under strain IDs C57BL/6J-Cul1^tm1Emac^, C57BL/6J-Herc1^tm1Emac^, C57BL/6J-Rb1cc1^tm1Emac^, and C57BL/6J-Xpo7^tm1Emac^.

#### Commercial mouse strains

C57BL/6J mice from The Jackson Laboratory (JAX #000664) were ordered for breeding the transgenic colonies. Additionally, female heterozygous B6.129P2(C)-Mecp2^tm1.1Bird^/J mice^37^ (JAX #003890) were purchased and bred with C57BL/6J males for harvesting primary astrocyte cultures (Fig. 5b) in comparison with the schizophrenia risk gene models.

#### Confinement stress

For confinement stress, an individual mouse was gently picked up by the tail and placed into a cardboard cup (Solo brand 32oz vented food containers; cat. KHB32A-2050) with the lid on for two hours. Mice had access to one food pellet from their homecage inside the cup, but no access to water.

#### Mouse tissue harvest

For endpoint tissue harvest, mice were anesthetized one at a time with 4.5% isoflurane and 1 L/min O_2_. Immediately before perfusion, we obtained blood samples by cutting an incision in the right atrium of the heart and collecting the blood that flowed out into the body cavity. ∼300µL of blood was transferred to a serum collection tube (Sarstedt 20.1290.100), mixed by inversion, incubated at room temperature for 30-60 minutes, and centrifuged at 10,000 x g for 10 minutes at 4°C. The serum fraction was collected, aliquoted into single use tubes on ice, and frozen at −80°C.

For fresh frozen brain tissue harvest, mice were perfused with cold HBSS [-] Calcium Chloride [-] Magnesium Chloride [-] Magnesium Sulfate (gibco 14175-095) at 3-4mL/min for a total of 5-10mL until visual clearing. The whole brain was extracted and frozen in liquid nitrogen vapors before storing in −80°C. Subsequent dissections of the prefrontal cortex were done in a cryostat at −20°C. A complete list of mouse metadata per experiment is available in Supplementary Table 1.

### Mouse tissue expression assays

*qPCR*. Stress induction was validated using qPCR to quantify the expression of glucocorticoid-induced gene *Fkbp5* (Extended Data Fig. 1a). First, we extracted RNA from brain tissue using the RNeasy Mini Kit (Qiagen cat. 74106). Then, we performed reverse transcription with the High-Capacity cDNA Reverse Transcription Kit (ThermoFisher cat. 4374966) and qPCR for *Fkbp5* and *Gapdh* in triplicate with Taqman reagents (gene expression assays Mm00487406_m1 and Mm99999915_g1). Resulting Cq values were averaged among technical replicates, excluding technical replicates with a Cq value more than 0.5 units away from all other replicates, normalized to *Gapdh*, and expressed as log2FoldChange from within-experiment controls.

#### Bulk tissue RNA-seq

Cortical regions were dissected from fresh frozen tissue targeting the prefrontal cortex for *Xpo7* or the somatosensory cortex for *Cul1*, *Herc1*, and *Rb1cc1* strains. For the cross-strain comparative analysis (Fig. 2c-g) samples included 3-6 naive mice per genotype of mixed sexes. All mice were 1-3 months old at the time of tissue harvest with matched littermate controls. *Xpo7* analysis for O-GlcNAc system phenotypes which persist across conditions (Fig. 6d) included both stressed and naive mice pooled together; n = 13 WT, 14 HET, 13 KO. High quality RNA was extracted using the RNeasy Mini Kit (Qiagen cat. 74106); all samples were ≥ 7.9 RIN with the vast majority > 9 RIN. 100 ng of RNA per sample was processed into RNA-seq libraries using the Truseq Stranded mRNA system (Illumina cat. 20020595). Libraries were paired-end sequenced to ∼50 million reads per sample on Illumina NovaSeq technology with read structure 150×8×8×150.

Reads were aligned to mouse genome GRCm39.103 using STAR version 2.7.10a with bamRemoveDuplicatesType = UniqueIdentical and twopassMode = Basic. Gene count tables were produced from the resulting bam alignments using the Rsubread version 2.16.0 function featureCounts() with options fracOverlap = 0.1, strandSpecific = 2, and ignoreDup = TRUE.

#### Differential expression analysis for bulk tissue RNA-seq

Raw gene counts from naive (unstressed) mouse cortex bulk RNA-seq were analyzed separately for each strain (*Cul1*, *Herc1*, *Rb1cc1*, *Xpo7*, n = 3-7 mice per group) with DESeq2^65^ version 1.34.0 (design: ∼ sex + genotype, WT as reference). Genes were included in the analysis if they had at least 10 counts in at least as many samples as the smallest genotype group of that strain. Size-factor normalization, dispersion estimation and Wald tests followed the DESeq2 defaults, with independent filtering at α = 0.05 and Benjamini–Hochberg adjustment. Each mutant genotype (HET, KO) was contrasted against WT, with a positive log2FoldChange meaning higher in the mutant. The full results related to Fig. 2c are available in Supplementary Table 6.

#### Proteomics

We prepared protein extractions from the frontal cortex from 4-6 mice per genotype by motorized homogenization of tissue in ice cold 5mM HEPES (pH 7.4), 1mM MgCl2, 0.5mM CaCl2. The cell suspensions were pelleted at 1,400 x g for 10 minutes and resuspended in 1% SDS. Tandem Mass Tag (TMT) mass spectrometry was performed and analyzed by either the Broad Proteomics Platform (*Xpo7*) or at the Harvard Center for Mass Spectrometry (*Cul1, Herc1, Rb1cc1*) with one plex per strain. Full analysis results are available in Supplementary Table 5.

#### Western blot analysis

Cortical tissue was homogenized in PBS containing 1% SDS and protease and phosphatase inhibitors, then sonicated. Cultured cells were lysed in RIPA buffer with protease inhibitors. Protein concentration was determined by BCA assay (Thermo Scientific), and equal amounts of protein were denatured in Laemmli sample buffer at 95 °C for 10 min, separated by SDS–PAGE and transferred to nitrocellulose membranes (Bio-Rad). Membranes were blocked with EveryBlot blocking buffer (Bio-Rad) and incubated overnight at 4 °C with primary antibodies against XPO7 (Santa Cruz Biotechnology, 390025), RB1CC1 (Proteintech, 17250-1-AP), CUL1 (Abcam, ab75817), OGA (Abcam, ab105217 or Proteintech, 14711-1-AP), TXN2 (Proteintech, 13089-1-AP), OCIAD2 (Thermo Scientific, PA5-59375), PCM1 (Cell Signaling Technologies, 5213), or O-GlcNAc (Invitrogen, MA1-072). After washing in TBST, membranes were incubated for 1 h at room temperature with HRP-conjugated secondary antibodies (Thermo Fisher Scientific, 31460 and 31430) or HRP-conjugated anti-β-actin (Sigma-Aldrich, A3854), and developed with chemiluminescent substrate (Thermo Scientific, 34508 and 34096). Band intensities were quantified in ImageJ and normalized to β-actin.

#### 10x snRNA-seq

For *Xpo7 in vivo* snRNA-seq (Fig. 1c-h and Fig. 4a-f), we used 10x Genomics workflows. Nuclei were extracted from fresh frozen brain tissue and sorted for DAPI+ as described in previous work (https://dx.doi.org/10.17504/protocols.io.bck6iuze). Then, we performed 10x NextGEM 3’ Gene Expression v3 according to the manufacturer’s instructions, loading 17,000 nuclei per 10x lane. The resulting libraries were sequenced using Illumina Novaseq technology to ≥50,000 reads per cell with standard 10x read structure. The data were processed using the CellRanger pipeline (v6.1.2) with genome reference refdata-cellranger-GRCm38.102-5.0.1. Nuclei were filtered to those that have ≥500 features and doublets and low quality cells were removed through iterative manual inspection in the Seurat R package.

#### Parse snRNA-seq

For *Cul1*, *Herc1*, and *Rb1cc1 in vivo* snRNA-seq (Fig. 4a-e), we implemented Parse Biosciences workflows. We used the Parse Evercode WT Mega Kit v2 following the manufacturer’s instructions alongside a Parse experiment representative. Nuclei were pooled evenly between samples and partitioned into sub-libraries, each containing representation from all 82 individual samples. We sequenced six sub-libraries with the read structure 130×8×8×86 using Illumina Novaseq. The FASTQs were processed into a combined all-well count matrix using Parse split-pipe v1.1.0 with genome reference mm10. Again, nuclei were filtered to those that have ≥500 features and doublets and low quality cells were removed.

#### Differential expression analysis for snRNA-seq

For differential gene expression analysis of mouse snRNA-seq data (Fig. 1e-h, Fig. 4a-f, Supplementary Table 2), we took a pseudocell aggregation and mixed model approach as described previously^66^. Pseudocells were generated within animals per cell type or per cell class (Astrocyte, Excitatory Neuron, Inhibitory Neuron, Microglia, Oligodendrocyte/OPC), with a minimum of 5 nuclei contributing to each pseudocell. For each cell type or cell class, differential gene expression was modeled using limma-trend^67^ version 3.50.0 (eBayes with trend = TRUE, robust = FALSE). First, genes were subsetted per cell type or cell class to genes meeting minimum representation criteria: summed CPM expression ≥ *numPseudoCells* / 3 or ≥ 15 and the number of pseudocells with nonzero counts ≥ *numPseudoCells* / 3 or ≥ 10. For each cell type or cell class, three separate model strategies per strain were run to capture contrasts for i) genotype effects within condition, ii) stress effects within genotype, and iii) genotype x stress interactions. Technical covariates included across all models accounted for sex, mitochondrial read percentage, as well as mouse as a random effect. For Parse data, we also included *Malat1* gene expression as a covariate. For *Xpo7* (10x) data, which was collected by multiple different experimenters at different times, tissue harvest batch was included as an additional covariate and p-values were conservatively adjusted using limma DREAM to penalize genes with high variance between batches. The WT stress analysis in Fig. 1c-h shows the *Xpo7* WT cohort, reanalyzed alongside *Xpo7* mutants in Fig. 4a-f. Differential gene expression results by cell class can be found in Supplementary Table 2.

#### TRADE analysis

Transcriptome-wide impact (TWI) of each genotype or stress contrast was estimated with TRADE version 0.1.0 and ashr version 2.2-63 (mode = “univariate”) separately for each strain, cell class, and contrast. The inputs were the unmoderated limma estimates from each fit (no eBayes shrinkage): log2 fold change, standard error (unscaled SD × residual sigma) and two-sided t-test p-value on the residual degrees of freedom. *Malat1*, a covariate in the model, was removed before running TRADE, as were the target knockout genes in each strain. Stress-responsive genes were supplied as a binary annotation table for the core gene sets per cell class (Fig. 4e, Extended Data Fig. 6d).

#### GSEA analysis

For WT stress pathway enrichments (Fig. 1f, Supplementary Table 3) and mutant vs. WT bulk RNA-seq pathway enrichments (Fig. 2e-g, Supplementary Table 3), differential gene expression statistics were taken from the mixed-model results (Supplementary Table 2, Supplementary Table 6). Genes were ranked by −log10(p-value), unsigned for WT stress (Fig. 1f) and signed by log2FoldChange direction in the mutant vs. WT analysis (Fig. 2e), and GSEA was run with fgsea^68^ version 1.20.0 against Gene Ontology gene sets (biological process, molecular function and cellular component; MSigDB C5, Mus musculus; custom GR target genes annotation set from Taqman Array RPPRJ2R)^69,70^, keeping sets of 15–500 genes (nPermSimple = 10000, seed 42). P-values were Benjamini–Hochberg adjusted across all gene sets within each cell class. The plotted terms are GR Target genes plus the single most significant molecular function (GOMF) term per cell class.

To assess GSEA convergence across mutant strains (Fig. 2e), we used four independent contrasts: the heterozygous (HET) genotype versus wild type (WT) in each strain (*Cul1*, *Herc1*, *Rb1cc1,* and *Xpo7*), each with its own WT reference. KO contrasts were not used because they have the same WT reference as HET and are therefore not independent analyses. GSEA (fgsea) was run per contrast on genes ranked by the signed DESeq2 Wald statistic against Gene Ontology gene sets (MSigDB C5, mouse), and terms with padj < 0.05 in at least one contrast (n = 658) were tested for concordance. For each term, the pooled effect was the mean NES across the four contrasts, shown with a 95% t-based confidence interval. Significance was assessed with a self-contained rotation test: limma-voom per strain (∼ sex + genotype) and limma fry per contrast, with the signed one-sided z-scores combined across contrasts by a correlation-aware Stouffer Z (the sum of z divided by sqrt(1′C1), where C is the correlation of NES across all scored GO terms). Biological process terms with p < 0.05 and the same NES sign in all four contrasts were retained (56 terms: 17 up, 39 down); these p-values are nominal, and no term passed BH-FDR < 0.05 across the candidate set. Redundant terms were reduced separately for up- and down-concordant terms using the REVIGO^71^ algorithm as implemented in rrvgo (SimRel semantic similarity, allowed similarity 0.3, score = −log10 p), giving 13 up and 9 down clusters, each represented by its lowest-p term. The six up and six down clusters with the largest mean NES (of the representative term) are shown. Full results can be found in Supplementary Table 3.

#### GWAS enrichment analysis

To test for GWAS enrichment among stress-responsive genes in mice (Fig. 1h), we used MAGMA.Celltyping version 2.0.10^72,73^. First, we defined loose gene sets per cell class (FDR < 0.2) and associated them with their human orthologs, only retaining genes with 1:1 ortholog mapping between mouse and human (Ensembl BioMart^74^). GWAS enrichments were calculated per cell class, conditioned on each cell class using the function calculate_conditional_geneset_enrichment(). In effect, this approach isolates whether stress-affected genes are enriched for GWAS signatures, while controlling for underlying cell class enrichment. P-values were BH-adjusted for multiple GWAS testing.

The GWAS summary statistics included in this analysis were downloaded from the Psychiatric Genomes Consortium (https://pgc.unc.edu/; Schizophrenia core ancestry^2^, Bipolar disorder^75^, PTSD^76^, ADHD^77^, Anxiety^78^, ASD^79^), the Complex Trait Genetics Lab (https://cncr.nl/ctg/; Alzheimer’s disease^80^, Neuroticism^81^), GSCAN PheWAS (https://gscan.psych.umn.edu/; Substance Use - drinks per week and cigarettes per day^82^), or the NHGRI-EBI GWAS catalog (https://www.ebi.ac.uk/gwas/studies/; BMI^83^).

#### Slope analysis

To test whether mutants have a dampened or exaggerated response to stress, the stress-vs-naive log2FoldChanges of each mutant genotype were compared with those of within-strain WT stress-vs-naive within each cell class (Astro, ExN, InN, MG, Oligo). The gene set was defined per class as the genes ranking in the top 500 by WT stress-vs-naive p-value in all four strains (Fig. 4d) or the genes ranking in the top 2,000 by WT stress-vs-naive p-value in all four strains (Extended Data Fig. 6a) or the genes ranking in the top 500 by mutant stress-vs-naive p-value in all four strains (Extended Data Fig. 6b). For each genotype and class, the mutant log2FoldChange was regressed on the WT log2FoldChange across these genes, and the slope was tested against 1 with emmeans::emtrends (version 1.8.9), where a slope below 1 means a weaker response in the mutant. The regression was also run in reverse (WT on mutant) with its slope tested against 1, and the forward and reverse slopes were required to fall on opposite sides of 1, to guard against regression dilution. A Pearson correlation between the two log2FoldChange vectors was also tested. Slope p-values were Bonferroni-corrected across all genotype-by-class tests (×2, covering the forward and reverse regressions). A comparison was called significant if the slope test p_adj_ < 0.01, the flip check passed, and the correlation p < 0.05.

### Human tissue cortisol response genomics

#### Patient biopsy collection

Patients were consented for retrieval of brain biopsies during ventriculoperitoneal shunt placement for treatment of their symptomatic adult hydrocephalus and the procedure was approved by the Research Ethics Committee of the Northern Savo Hospital District (decision No. 276/13.02.00/2016).

#### Cortisol treatment

350 µm thick cortical biopsy slices were kept in recovery solution (sol. B, see Gazestani et al., 2023) at 34-35°C for 45 min, 50 ml/slice, bubbled constantly with 95 % O2/5 % CO2. After this, the temperature was elevated to 36-37°C and either hydrocortisone (1000 nM) or equal volume of diluent (EtOH) was added. After exactly 2 hours the slices were transferred to sterile 1.5 ml tubes, snap frozen in liquid N2 and stored at −70°C.

#### Library construction and sequencing

Fresh frozen tissue was dissociated to isolate nuclei using the Invent Kit BN020 and associated protocol. Then, the nuclei were processed for paired snRNA-seq and snATAC-seq with the 10x Genomics Next GEM Epi Multiome system. Indexed libraries were quantified and analyzed with Agilent Tapestation to confirm expected fragment size distribution, then pooled for sequencing. Samples were sequenced paired end to >50,000 RNA and >50,000 ATAC fragments per cell with Illumina NovaSeq technology with cycle numbers as follows: gene expression 28×10×10×90; ATAC-seq 50×8×24×49.

#### Data processing

The 10x data were processed using cellranger-arc-2.0.2 with genome reference GRCh38-2024-A and analyzed using the Signac 1.14.0 and Seurat 4.3.0 packages in R 4.1.2. Nuclei were filtered for nCount_ATAC 1,000-100,000, nCount_RNA 500-45,000, and nucleosome_signal < 1 and additional low-quality cells and doublets were manually filtered out based on iterative fine resolution subclustering and marker analysis. Final clusters were annotated to cell classes based on marker gene expression.

#### Differential gene expression and differential chromatin accessibility analyses

Raw counts from the multiome object were aggregated into pseudobulk profiles by summing counts over all cells sharing the same cell-type, donor, and treatment. Pseudobulk samples with fewer than 10 cells were dropped. Cell types were collapsed into five classes for ATAC (Astrocytes, Excitatory neurons, Inhibitory neurons, Microglia, Oligodendrocytes). Each class was analyzed separately with DESeq2^65^ version 1.34.0 (design ∼ treatment + donor). RNA features were kept if they had at least 20 counts in at least half of the pseudobulk samples; ATAC peaks were kept if they had at least 50 counts in at least half of the samples. Differential expression and accessibility between CORT and vehicle were tested with DESeq2 Wald tests, with results() defaults for independent filtering and Benjamini–Hochberg adjustment, using CORT vs. veh as the contrast (positive log2FC = higher with CORT).

#### GSEA and GWAS enrichment analysis

GSEA and GWAS enrichments for cortisol-responsive gene sets were performed using fgsea^68^ version 1.20.0 and MAGMA.Celltyping version 2.0.10^72,73^ as described for the parallel mouse analysis. In this case, cortisol-responsive gene sets were defined as the union of differentially expressed genes (nominal p < 0.05) among neuron (ExN, InN) and non-neuron (Astro, Oligo, Micro) classes and were conditioned on overall enrichment for the same pooled category. OPCs were excluded from enrichment analysis due to variable representation from donors.

### Mouse behavior and physiology

#### Corticosterone ELISA

Aliquoted serum was thawed on ice and tested for corticosterone levels using assay Abcam AB108821 following manufacturer instructions.

#### MoSeq recording

Mice were tested at 3 months old (P82-103). Mice were transported briefly from their homecage to the testing room (naive condition) or first underwent confinement stress (stress condition) for 2 hours before being placed into the center of a circular arena (17 in. diameter, 14 in. height) and allowed to move freely for 10 minutes during recording. An Xbox Kinect camera mounted ∼60 cm above the arena floor was used to capture three-dimensional positional information via depth imaging at 30 frames per second. The arena was cleaned with ethanol between mice.

#### MoSeq data analysis

MoSeq recordings were processed and modeled according to the standard MoSeq analysis pipeline^35^. Depth data was first processed to extract an 80 x 80 pixel representation of the mouse in each recorded frame, as well as useful scalar information such as position, velocity, height, and area of the mouse. Video extractions were visually inspected to confirm accurate detection of the mouse. In order to control for size differences between mice, we used a pre-trained neural network to normalize the size of the mouse in each frame. Principal component analysis was performed on this size-normalized high-dimensional data set (1,600 pixels per frame) to reduce to 10 principal components accounting for >90% of variance.

In order to define a library of subsecond behavioral motifs (called “syllables”), the data set was modeled using an autoregressive hidden Markov model (AR-HMM). The stickiness parameter kappa was tuned so that the mean syllable duration determined by the model closely matched the mean block duration in the unmodeled data. The final model was fitted over 500 Gibbs sampling iterations using a robust AR-HMM with t-distribution to tolerate more noise, with kappa = 1e+11. The model learned 50 syllables, and the first 43 accounted for >99% of frames. From this model, each frame was assigned a syllable label. We visually inspected example video segments of each syllable to qualitatively assign them a syllable category (fast/slow locomotion, pause, rear, wall rear, fall from rear, upward exploration).

#### MoSeq PCA analysis

For each of the 50 syllables we calculated usage (the fraction of syllable onsets in the window), mean bout duration (in frames, bouts assigned to the window by onset time), mean 2D velocity, and mean distance to the arena center (pixels), giving 200 features per session. Frames not assigned to a syllable (<0.02% of frames) were excluded. For syllables not expressed in a session, kinematic values were set to the feature mean and usage values were set to zero. Features were z-scored and analyzed by principal component analysis (20 components; PC1 and PC2 explained 9.5% and 7.0% of the variance). Analyses were run in Python 3.7.10 (pandas 1.0.5, NumPy 1.21.4, scikit-learn 0.22.2; StandardScaler, PCA, random_state = 42).

#### State-hierarchical MoSeq analysis

State-hierarchical MoSeq identifies high-level, longer-duration behavioral states based on the sequences of MoSeq syllable assignments for each frame defined in the MoSeq model above. Hyperparameters were chosen by following the state-moseq parameter-scan tutorial, with every chain run to a plateau. Step 1, kappa (the stickiness/state-duration prior): with 5 states, a coarse grid (3×10³–1.2×10⁵), a fine grid (6 values between 4.2×10⁴ and 7.1×10⁴) and extra seeds at the two candidate values gave 5 seeds per candidate. State durations were bimodal, either short (< 1.5 s) or long (≥ 10 s), and no kappa had a median duration inside the 2–9 s target window taken from the mutual-information analysis. Following the tutorial’s fallback, kappa was set to 65,708 (the value whose median duration was closest to the target in log-duration space; median 20.7 s, with 4 of 5 seeds in the long regime). Step 2, number of states: at fixed kappa, 2–10 states were fit with 3 seeds each for 500 iterations. Log probability rose monotonically once chains reached the long regime, so the number of states was chosen by cross-seed reproducibility (median pairwise adjusted Rand index), which was highest at 6 states (0.51; 5: 0.37, 7: 0.49). All six states had at least 2% usage and all six-state seeds reached the long regime. Final model: three seeds were run for 1,000 iterations at kappa 65,708 with 6 states. The seed with the highest mean ARI to the others (seed 4) was used for downstream analyses.

#### Light-dark box

Mice were tested at 3 months old (P81-106). Mice were transported briefly from their homecage to the testing room (naive) or first underwent confinement stress (stress) before being placed into a square arena divided into two zones, one covered with black walls (dark zone) and one uncovered with white walls (light zone) (Stoelting cat. 63101). Clear walls were covered with white siding to minimize external cues. Black siding was made from infrared-transparent material to enable camera tracking. Mice were recorded while freely moving for 5 minutes using an infrared-capable camera (Stoelting cat. 60607) and tracked with EthoVision software to measure velocity and time spent in light vs. dark zones.

#### Additional behavioral testing

Breeder pairs were sent to Boston Children’s Hospital Animal Behavior & Physiology Core where they were bred and adult offspring were tested against WT littermates for standard battery of behaviors (Extended Data Fig. 4a-d): Prepulse inhibition, novel object recognition, social recognition, and sociability. *Herc1* mice were not able to breed successfully after transfer and were therefore not tested.

#### Blood CBC testing

Whole blood was extracted from anesthetized mice using submandibular blood collection and collected in EDTA-coated tubes (Sarstedt cat. 20.1278.100). CBCs were conducted through the Clinical Pathology Laboratory at Massachusetts General Hospital. We analyzed genotype effects for each measurement category using linear models with covariates for age and sex (Extended Data Table 1).

#### Functional ultrasound (fUS)imaging

fUS imaging was conducted on 2-month-old male mice, selected to yield an optimal signal-to-noise ratio. Prior to imaging, mice underwent a stress protocol wherein they were placed in a lidded cardboard cup, modified with four ventilation holes and containing food pellets, for a duration of two hours. Immediately following this period, animals were transferred to the fUS scanning setup. The scalp hair was shaved and completely cleared using depilatory cream, enabling transcranial imaging without the requirement of a cranial window. During the entire scanning procedure, mice were maintained under light sedation using a combination of low-dose isoflurane (0.5%) and dexmedetomidine (0.05 mg/kg, subcutaneously). This regimen was selected to minimize anesthetic-related alterations in spontaneous brain activity while maintaining stable imaging conditions. Resting-state functional connectivity (rsFc) matrices obtained under this regimen are broadly comparable to those observed in awake mice, despite modest attenuation of power Doppler signal intensity.

Data acquisition utilized an Iconeus fUS imaging system (Iconeus, France) equipped with a multi-array probe consisting of four panels, executing four positional movements per full volumetric sweep. To anatomically map the vascular data, raw images from each slice were co-registered to the Allen Institute mouse coronal reference atlas and structural labels. This registration applied either rigid or affine transformations, with the specific model selected based on which yielded the highest spatial correlation value. Following anatomical alignment, the fractional change in cerebral blood volume (CBV). DF/F0 CBV was extracted for each defined brain region of interest (ROI). The extracted CBV time-series signals were then temporally realigned to correct for offsets introduced by the probe’s moving sequence, followed by linear drift removal and temporal post-processing. To quantify rsFC, ROI-to-ROI correlation matrices were computed for each mouse. Pearson’s correlation coefficients (r) were subsequently transformed using Fisher’s r-to-z-transformation to calculate corresponding statistical p-values. Group-level differences in functional connectivity and the statistical significance of specific ROI pairs were subsequently evaluated by applying two-sample t-tests to the z-transformed correlation matrices. The results were visualized anatomically using the brainglobe-heatmap package version 0.6.0 in Python 3.11.14 (Fig. 3h).

### Mouse primary astrocytes

#### Collection and culture

Astrocytes were harvested from P0-P2 pups. Pups were anesthetized on ice before decapitation and brain extraction. To isolate the cortex and hippocampus, the striatum, mid brain, and hind brain were cut away and discarded. The meninges were removed and the brain was placed into ice cold HBSS. Brains were dissociated through trituration in Dulbecco’s Modified Eagle’s Medium (DMEM) with 10% Fetal Bovine Serum (FBS) and 1% Penicillin-Streptomycin. The cell suspension was centrifuged at 300 x g for 5 minutes, and cells were resuspended and plated in a T75 flask. Cells were washed after 24 hours in culture to remove dead and non-adherent cells. After a week in culture, cells were shaken at 240 rpm overnight, then washed to remove less adherent cells (oligodendrocytes, microglia, OPCs). After another week in culture, cells were shaken and washed again to achieve an astrocyte monoculture. At this point, cells were detached and either frozen in freezing medium (Fisher cat. 12648010) or replated in a 12-well plate at a density of 100,000 cells/mL. All sample metadata and experimental treatments are described in Supplementary Table 8.

#### Astrocyte treatments

Cells were treated by full media replacement including with fresh NbActiv4 plus treatment or vehicle compounds. For conditions with multiple staged treatments, secondary treatments were added into the experiment media already on cells and gently pipetted to mix. For Fig. 5b-c, treatments included CORT (hydrocortisone; Sigma-Aldrich H0888) for two hours at 0.1µM - 1µM doses, or 1µM CORT + 0.333µM mifepristone (Sigma-Aldrich M8046). For Fig. 6f-g, total treatments were four hours long, beginning at time 0 with a full media change including a pre-treatment agent if applicable, followed by addition of glutamate (Sigma-Aldrich 49621) at 1hr (50µM or 100µM Fig. 6f; 50µM Fig. 6g), and the addition of 1µM CORT at 2hr. Harvest occurred at 4 hours, 2 hours after the CORT application. Pre-treatment agents included Thiamet-G (5µM; MedChemExpress HY-12588) and TFB-TBOA (0.1µM or 0.02µM; MedChemExpress HY-107521). Treatment wells were always performed alongside a matched vehicle well from the same culture, following exactly the same experimental procedure, excluding the pharmacological agents but including matched solvents (final concentration <1% EtOH and DMSO).

#### Bulk RNA-seq

Cells were lysed directly in-well immediately after treatment and processed for RNA extraction using the RNeasy Mini Kit (Qiagen cat. 74106). We processed 250ng of RNA input with the Truseq Stranded mRNA kit (Illumina cat. 20020595) and sequenced libraries to >30 million reads per sample using Illumina NovaSeq with paired-end read structure 150×8×8×150. RNA-seq reads were processed and differential expression analysis was performed under the same pipelines as described for bulk tissue RNA-seq above (results in Supplementary Table 8).

#### Gene set score analysis

An *in vitro* core stress gene set (103 up-regulated and 23 down-regulated genes) was defined from a pooled model across all genotypes, regressing out genotype as a covariate to isolate consistent effects (p_adj_ < 0.01). Lowly expressed genes were removed (count > 50 in at least ∼10% of samples) before ranking. For each sample, genes were ranked by expression and simpleScore (signscore^84^) was used to compute an UpScore (how highly the up-signature genes rank) and a DownScore (the same for the down-signature genes), with direction known. They were combined into a size-weighted score, UpScore + (n_down / n_up) × DownScore, where the weight is 23/103 ≈ 0.22. For visualization, this score was batch-corrected so scores from different extraction days or rounds sit on one scale, using WT CORT condition as the anchor for batch scaling (Fig. 5b-c, Fig. 6f-g, Extended Data Fig. 8b,c). For statistical analysis, individual models were fit per strain on the raw weighted score (log-transformed) and batch was accounted for in the mixed model: ∼ genotype + (1 | round/extractionDay) using lme4 version 1.1.33 and lmerTest version 3.1.3 in R (Fig. 5b). Samples from the same donor cell line were treated as independent if they were frozen and thawed in a new experiment batch, with the vast majority of donor cell lines contributing only 1 or 2 batch observations; well replicates from the same donor and batch were collapsed to one observation for statistical analysis.

#### ATAC-seq

Cells were harvested by cell scraping, pelleted at 600 xg for 3 minutes at room temperature, and nuclei were extracted using CUTANA Nuclei Extraction Protocol (EpiCypher cat. 21-1026). Transposition was performed on 50,000 nuclei in 50µL with 2.5µL Tn5 (Illumina cat. 20060060)^85^. Libraries were amplified to 1/3 saturation (as determined by a qPCR side reaction) and size selection was performed using Ampure XP beads targeting fragment sizes 100-1,000bp. Final libraries were pooled and sequenced using Illumina NovaSeq to 100 million reads per sample with read structure 150×8×8×150.

ATAC-seq FASTQs were processed with the ENCODE ATAC-seq pipeline through the Terra workflow for peak calling and quality checks using genome mm10^86^. Samples were processed in groups of biological replicates (separated by genotype and treatment). Later, bams were also realigned to genome genome GRCm39.103 using STAR for direct compatibility with the RNA alignment pipeline. Counts were generated using Rsubread version 2.16.0 featureCounts() for the union set of optimal FDR peaks across groups within the CORT or HDACi experiments separately (directly overlapping peaks were merged using bedtools merge^87^).

Differential accessibility analysis was performed in DESeq2^65^ version 1.34.0 (design ∼ treatment + donor) for WT or mutant samples separately. For both CORT (Fig. 5d, Extended Data Fig. 9a-c, Supplementary Table 9) and HDACi experiments (Extended Data Fig. 9d-f, Supplementary 9), three peak sets were defined by FDR < 0.01: WT only, mutant only, and shared sets. Sequences were extracted at the peak coordinates with bedtools getfasta version 2.30.0 from. Motif enrichment was tested with AME^88^ from the MEME Suite version 5.5.9, with each peak set against all peaks from the same analysis as the control and the JASPAR 2024 CORE vertebrates non-redundant motif collection^89^ (otherwise default AME settings). Motifs were ranked by AME’s E-value (adjusted p-value corrected for the number of motifs tested).

#### Glutamate ELISA

Glutamate uptake was assessed by treating cells with 100µM Glu, sampling the media over time (0hr, 1hr, 3hr), and testing the media Glu concentrations with ELISA kit (Abcam cat. ab83389) following the manufacturer’s guidelines. Uptake was normalized by protein content as an approximation of cell number, quantified by lysing the entire well contents using RIPA buffer with protease inhibitors and applying the Pierce Dilution-Free Rapid Gold BCA Protein Assay Kit (Thermo Scientific cat. A55860). Uptake values were normalized to Time 0hr per sample and scaled by a batch correction factor between experiment batches for Time 1hr and Time 3hr using the grand WT mean as the anchor.

### Statistical information

Statistical tests are two-tailed unless stated (MAGMA and the unsigned-ranking gene-set tests are one-tailed), and significance was declared at P < 0.05 (* P < 0.05, ** P < 0.01, *** P < 0.001). Exact tests, sample sizes, degrees of freedom, test statistics, P values and any multiple-comparison correction are given for each panel in Supplementary Table 9. The unit of replication is the mouse. For astrocyte cultures, technical replicates were merged; donor cultures that were frozen and thawed in a new batch for a new experiment were treated as independent samples (each donor reused only once or twice). Two-group comparisons used Welch’s or paired t-tests, Mann–Whitney/Wilcoxon tests, or permutation tests as noted, and correlations used Pearson’s test. Data with litter, batch or donor structure (light–dark box behavior, Oga expression, and cortisol-signature and glutamate-uptake measures) were analyzed with linear mixed-effects models (lme4/lmerTest, Satterthwaite degrees of freedom). Stress effects on MoSeq state usage were tested by permutation. Differential expression used DESeq2 or limma (voom or trend, with mouse as a random effect for single-nucleus pseudocells), proteomics used moderated t-tests from the proteomics core, and gene-set enrichment used fgsea, limma fry/roast or MAGMA. Transcriptomic and proteomic hits used Benjamini–Hochberg-adjusted P < 0.05, with the adjustment scope given per panel. In the glutamate-uptake assays, 2 of 23 primary cultures (one HET, one WT) were excluded based on a robust z-score (median/MAD within batch and genotype at 3 h) of |z| > 2; post-hoc analysis revealed signs of unusual levels of astrocyte purity in these cultures. In the cortisol-signature analysis (Fig. 6g, bottom), one low WT outlier sample was excluded. One mouse was excluded from the snRNA-seq analysis for inflammatory dermatitis, and one from the light–dark box analysis (Fig. 3e–g) for microphthalmia, both noted at the time of collection. No other data were excluded.

## References

1. Owen, M. J., Sawa, A. & Mortensen, P. B. Schizophrenia. Lancet 388, 86–97 (2016).

2. Trubetskoy, V. et al. Mapping genomic loci implicates genes and synaptic biology in schizophrenia. Nature 604, 502–508 (2022).

3. Lam, M. et al. Comparative genetic architectures of schizophrenia in East Asian and European populations. Nat. Genet. 51, 1670–1678 (2019).

4. Pocklington, A. J. et al. Novel findings from CNVs implicate inhibitory and excitatory signaling complexes in schizophrenia. Neuron 86, 1203–1214 (2015).

5. Farsi, Z. & Sheng, M. Molecular mechanisms of schizophrenia: Insights from human genetics. Curr. Opin. Neurobiol. 81, 102731 (2023).

6. Singh, T. et al. Rare coding variants in ten genes confer substantial risk for schizophrenia. Nature 604, 509–516 (2022).

7. Sealock, J. M. et al. Analysis of rare coding variation identifies new genetic contributors to schizophrenia. bioRxivorg 2026.09.18.752670 (2026) doi:10.64898/2026.09.18.752670.

8. Farsi, Z. et al. Brain-region-specific changes in neurons and glia and dysregulation of dopamine signaling in Grin2a mutant mice. Neuron 111, 3378–3396.e9 (2023).

9. Mukai, J. et al. Recapitulation and reversal of schizophrenia-related phenotypes in Setd1a-deficient mice. Neuron 104, 471–487.e12 (2019).

10. Nagahama, K. et al. Setd1a insufficiency in mice attenuates excitatory synaptic function and recapitulates schizophrenia-related behavioral abnormalities. Cell Rep. 32, 108126 (2020).

11. Song, B. J. et al. Elevated synaptic PKA activity and abnormal striatal dopamine signaling in Akap11 mutant mice, a genetic model of schizophrenia and bipolar disorder. Nat. Commun. 16, 10793 (2025).

12. Perzel Mandell, K. A., et al. Meta-analysis of the brain transcriptomes of multiple genetic mouse models of schizophrenia highlights dysregulation in striatum and thalamus. Transl. Psychiatry 15, 345 (2025).

13. French, H. et al. Developmentally dynamic, non-convergent transcriptomic profiles in CNV models for schizophrenia risk. Mol. Psychiatry 31, 6255–6266 (2026).

14. Hillenmeyer, M. E. et al. The chemical genomic portrait of yeast: uncovering a phenotype for all genes. Science 320, 362–365 (2008).

15. Hillenmeyer, M. E. et al. Systematic analysis of genome-wide fitness data in yeast reveals novel gene function and drug action. Genome Biol. 11, R30 (2010).

16. Lee, M. N. et al. Common genetic variants modulate pathogen-sensing responses in human dendritic cells. Science 343, 1246980 (2014).

17. Fairfax, B. P. et al. Innate immune activity conditions the effect of regulatory variants upon monocyte gene expression. Science 343, 1246949 (2014).

18. Mizrahi, R. et al. Increased stress-induced dopamine release in psychosis. Biol. Psychiatry 71, 561–567 (2012).

19. Bhattacharyya, S. et al. Stressful life events and relapse of psychosis: analysis of causal association in a 2-year prospective observational cohort of individuals with first-episode psychosis in the UK. Lancet Psychiatry 10, 414–425 (2023).

20. The Boston Collaborative Drug Surveillance Program. Acute adverse reactions to prednisone in relation to dosage. Clin. Pharmacol. Ther. 13, 694–698 (1972).

21. McEwen, B. S. Physiology and neurobiology of stress and adaptation: central role of the brain. Physiol. Rev. 87, 873–904 (2007).

22. de Kloet, E. R., Joëls, M. & Holsboer, F. Stress and the brain: from adaptation to disease. Nat. Rev. Neurosci. 6, 463–475 (2005).

23. Joyce, M. K. P., Uchendu, S. & Arnsten, A. F. T. Stress and inflammation target dorsolateral prefrontal cortex function: Neural mechanisms underlying weakened cognitive control. Biol. Psychiatry 97, 359–371 (2025).

24. Liao, C. et al. Rare coding variation implicates thirteen genes in bipolar disorder across 232,536 individuals from global populations. medRxiv 2026.09.30.26364416 (2026) doi:10.64898/2026.09.30.26364416.

25. Pedrazza, L. et al. HERC1 deficiency causes osteopenia through transcriptional program dysregulation during bone remodeling. Cell Death Dis. 14, 17 (2023).

26. Modepalli, S. et al. An in vivo model for elucidating the role of an erythroid-specific isoform of nuclear export protein exportin 7 (Xpo7) in Murine erythropoiesis. Exp. Hematol. 114, 22–32 (2022).

27. Wei, H., Gan, B., Wu, X. & Guan, J.-L. Inactivation of FIP200 leads to inflammatory skin disorder, but not tumorigenesis, in conditional knock-out mouse models. J. Biol. Chem. 284, 6004–6013 (2009).

28. Mashimo, T. et al. Progressive Purkinje cell degeneration in tambaleante mutant mice is a consequence of a missense mutation in HERC1 E3 ubiquitin ligase. PLoS Genet. 5, e1000784 (2009).

29. Liang, C.-C., Wang, C., Peng, X., Gan, B. & Guan, J.-L. Neural-specific deletion of FIP200 leads to cerebellar degeneration caused by increased neuronal death and axon degeneration. J. Biol. Chem. 285, 3499–3509 (2010).

30. Toyoda, S. et al. Schizophrenia-related Xpo7 haploinsufficiency leads to behavioral and nuclear transport pathologies. EMBO Rep. 26, 948–981 (2025).

31. Arnsten, A. F. T. Prefrontal cortical network connections: key site of vulnerability in stress and schizophrenia. Int. J. Dev. Neurosci. 29, 215–223 (2011).

32. von Ziegler, L. M. et al. Multiomic profiling of the acute stress response in the mouse hippocampus. Nat. Commun. 13, 1824 (2022).

33. Nadig, A. et al. Transcriptome-wide analysis of differential expression in perturbation atlases. Nat. Genet. 57, 1228–1237 (2025).

34. Braff, D. L., Grillon, C. & Geyer, M. A. Gating and habituation of the startle reflex in schizophrenic patients. Arch. Gen. Psychiatry 49, 206–215 (1992).

35. Wiltschko, A. B. et al. Revealing the structure of pharmacobehavioral space through motion sequencing. Nat. Neurosci. 23, 1433–1443 (2020).

36. Weinreb, C. et al. Spontaneous behavior is a succession of self-directed tasks. Neuron 114, 922–937.e12 (2026).

37. Guy, J., Hendrich, B., Holmes, M., Martin, J. E. & Bird, A. A mouse Mecp2-null mutation causes neurological symptoms that mimic Rett syndrome. Nat. Genet. 27, 322–326 (2001).

38. Fan, J. et al. O-GlcNAc transferase in astrocytes modulates depression-related stress susceptibility through glutamatergic synaptic transmission. J. Clin. Invest. 133, e160016 (2023).

39. Paton, S. E. & Menard, C. Glutamate shall not pass: a mechanistic role for astrocytic O-GlcNAc transferase in stress and depression. J. Clin. Invest. 133, e168662 (2023).

40. Liu, Y. et al. O-GlcNAcylation: the ‘stress and nutrition receptor’ in cell stress response. Cell Stress Chaperones 26, 297–309 (2021).

41. Aksu, M. et al. Xpo7 is a broad-spectrum exportin and a nuclear import receptor. J. Cell Biol. 217, 2329–2340 (2018).

42. Magistretti, P. J. & Allaman, I. A cellular perspective on brain energy metabolism and functional imaging. Neuron 86, 883–901 (2015).

43. Arloth, J. et al. Genetic Differences in the Immediate Transcriptome Response to Stress Predict Risk-Related Brain Function and Psychiatric Disorders. Neuron 86, 1189–1202 (2015).

44. Penner-Goeke, S. et al. High-throughput screening of glucocorticoid-induced enhancer activity reveals mechanisms of stress-related psychiatric disorders. Proc. Natl. Acad. Sci. U. S. A. 120, e2305773120 (2023).

45. Elbau, I. G. et al. The brain’s hemodynamic response function rapidly changes under acute psychosocial stress in association with genetic and endocrine stress response markers. Proc. Natl. Acad. Sci. U. S. A. 115, E10206–E10215 (2018).

46. McEweno, B. S. Stress, adaptation, and disease. Allostasis and allostatic load. Ann. N. Y. Acad. Sci. 840, 33–44 (1998).

47. McEwen, B. S. Protective and damaging effects of stress mediators: central role of the brain. Prog. Brain Res. 122, 25–34 (2000).

48. Scheinman, R. I., Cogswell, P. C., Lofquist, A. K. & Baldwin, A. S., Jr. Role of transcriptional activation of I kappa B alpha in mediation of immunosuppression by glucocorticoids. Science 270, 283–286 (1995).

49. Auphan, N., DiDonato, J. A., Rosette, C., Helmberg, A. & Karin, M. Immunosuppression by glucocorticoids: inhibition of NF-kappa B activity through induction of I kappa B synthesis. Science 270, 286–290 (1995).

50. Raison, C. L. & Miller, A. H. When not enough is too much: the role of insufficient glucocorticoid signaling in the pathophysiology of stress-related disorders. Am. J. Psychiatry 160, 1554–1565 (2003).

51. Moghaddam, B. Stress preferentially increases extraneuronal levels of excitatory amino acids in the prefrontal cortex: comparison to hippocampus and basal ganglia. J. Neurochem. 60, 1650–1657 (1993).

52. Yuen, E. Y. et al. Acute stress enhances glutamatergic transmission in prefrontal cortex and facilitates working memory. Proc. Natl. Acad. Sci. U. S. A. 106, 14075–14079 (2009).

53. Popoli, M., Yan, Z., McEwen, B. S. & Sanacora, G. The stressed synapse: the impact of stress and glucocorticoids on glutamate transmission. Nat. Rev. Neurosci. 13, 22–37 (2011).

54. Javitt, D. C. & Zukin, S. R. Recent advances in the phencyclidine model of schizophrenia. Am. J. Psychiatry 148, 1301–1308 (1991).

55. Krystal, J. H. et al. Subanesthetic effects of the noncompetitive NMDA antagonist, ketamine, in humans. Psychotomimetic, perceptual, cognitive, and neuroendocrine responses: Psychotomimetic, perceptual, cognitive, and neuroendocrine responses. Arch. Gen. Psychiatry 51, 199–214 (1994).

56. de Bartolomeis, A. et al. Linking inflammation, aberrant glutamate-dopamine interaction, and post-synaptic changes: Translational relevance for schizophrenia and antipsychotic treatment: A systematic review. Mol. Neurobiol. 59, 6460–6501 (2022).

57. Buck, S. A., Quincy Erickson-Oberg, M., Logan, R. W. & Freyberg, Z. Relevance of interactions between dopamine and glutamate neurotransmission in schizophrenia. Mol. Psychiatry 27, 3583–3591 (2022).

58. Cui, L. et al. Loss of schizophrenia risk gene XPO7 disrupts neuronal excitability and network regularity via altered Na+ channel dynamics in human neurons. Mol. Psychiatry 31, 4995–5013 (2026).

59. Vallejo-Illarramendi, A., Torres-Ramos, M., Melone, M., Conti, F. & Matute, C. Clozapine reduces GLT-1 expression and glutamate uptake in astrocyte cultures. Glia 50, 276–279 (2005).

60. Rocha, A. et al. Clozapine induces astrocyte-dependent FDG-PET hypometabolism. Eur. J. Nucl. Med. Mol. Imaging 49, 2251–2264 (2022).

61. Anand, R. et al. Adjunctive treatment with evenamide, a glutamate modulator, is associated with clinically meaningful benefits in patients with treatment-resistant schizophrenia and inadequate response to antipsychotics: recent clinical findings from randomized trials. Ther. Adv. Psychopharmacol. 16, 20451253251414529 (2026).

62. Meylan, E. M., Halfon, O., Magistretti, P. J. & Cardinaux, J.-R. The HDAC inhibitor SAHA improves depressive-like behavior of CRTC1-deficient mice: Possible relevance for treatment-resistant depression. Neuropharmacology 107, 111–121 (2016).

63. Yin, L. et al. Asperuloside suppresses the progression of depression through O-GlcNAcylation of IκBα and regulating NFκB signaling. J. Pharmacol. Sci. 157, 179–188 (2025).

64. Göver, T. & Slezak, M. Targeting glucocorticoid receptor signaling pathway for treatment of stress-related brain disorders. Pharmacol. Rep. 76, 1333–1345 (2024).

65. Love, M. I., Huber, W. & Anders, S. Moderated estimation of fold change and dispersion for RNA-seq data with DESeq2. Genome Biol. 15, 550 (2014).

66. Gazestani, V. et al. Early Alzheimer’s disease pathology in human cortex involves transient cell states. Cell 186, 4438–4453.e23 (2023).

67. Sartor, M. A. et al. Intensity-based hierarchical Bayes method improves testing for differentially expressed genes in microarray experiments. BMC Bioinformatics 7, 538 (2006).

68. Subramanian, A. et al. Gene set enrichment analysis: a knowledge-based approach for interpreting genome-wide expression profiles. Proc. Natl. Acad. Sci. U. S. A. 102, 15545–15550 (2005).

69. Ashburner, M. et al. Gene ontology: tool for the unification of biology. The Gene Ontology Consortium. Nat. Genet. 25, 25–29 (2000).

70. Gene Ontology Consortium. The Gene Ontology knowledgebase in 2026. Nucleic Acids Res. 54, D1779–D1792 (2026).

71. Supek, F., Bošnjak, M., Škunca, N. & Šmuc, T. REVIGO summarizes and visualizes long lists of gene ontology terms. PLoS One 6, e21800 (2011).

72. de Leeuw, C. A., Mooij, J. M., Heskes, T. & Posthuma, D. MAGMA: generalized gene-set analysis of GWAS data. PLoS Comput. Biol. 11, e1004219 (2015).

73. Skene, N. G. et al. Genetic identification of brain cell types underlying schizophrenia. Nat. Genet. 50, 825–833 (2018).

74. Kinsella, R. J. et al. Ensembl BioMarts: a hub for data retrieval across taxonomic space. Database (Oxford) 2011, bar030 (2011).

75. Mullins, N. et al. Genome-wide association study of more than 40,000 bipolar disorder cases provides new insights into the underlying biology. Nat. Genet. 53, 817–829 (2021).

76. Nievergelt, C. M. et al. International meta-analysis of PTSD genome-wide association studies identifies sex- and ancestry-specific genetic risk loci. Nat. Commun. 10, 4558 (2019).

77. Demontis, D. et al. Genome-wide analyses of ADHD identify 27 risk loci, refine the genetic architecture and implicate several cognitive domains. Nat. Genet. 55, 198–208 (2023).

78. Forstner, A. J. et al. Genome-wide association study of panic disorder reveals genetic overlap with neuroticism and depression. Mol. Psychiatry 26, 4179–4190 (2021).

79. Autism Spectrum Disorders Working Group of The Psychiatric Genomics Consortium. Meta-analysis of GWAS of over 16,000 individuals with autism spectrum disorder highlights a novel locus at 10q24.32 and a significant overlap with schizophrenia. Mol. Autism 8, 21 (2017).

80. Wightman, D. P. et al. A genome-wide association study with 1,126,563 individuals identifies new risk loci for Alzheimer’s disease. Nat. Genet. 53, 1276–1282 (2021).

81. Nagel, M., Speed, D., van der Sluis, S. & Østergaard, S. D. Genome-wide association study of the sensitivity to environmental stress and adversity neuroticism cluster. Acta Psychiatr. Scand. 141, 476–478 (2020).

82. Liu, M. et al. Association studies of up to 1.2 million individuals yield new insights into the genetic etiology of tobacco and alcohol use. Nat. Genet. 51, 237–244 (2019).

83. Locke, A. E. et al. Genetic studies of body mass index yield new insights for obesity biology. Nature 518, 197–206 (2015).

84. Foroutan, M. et al. Single sample scoring of molecular phenotypes. BMC Bioinformatics 19, 404 (2018).

85. Buenrostro, J. D., Wu, B., Chang, H. Y. & Greenleaf, W. J. ATAC-seq: A method for assaying chromatin accessibility genome-wide: ATAC-seq for assaying chromatin accessibility. Curr. Protoc. Mol. Biol. 109, 21.29.1–21.29.9 (2015).

86. Hitz, B. C. et al. The ENCODE uniform analysis pipelines. Res. Sq. rs.3.rs–3111932 (2023) doi:10.21203/rs.3.rs-3111932/v1.

87. Quinlan, A. R. & Hall, I. M. BEDTools: a flexible suite of utilities for comparing genomic features. Bioinformatics 26, 841–842 (2010).

88. McLeay, R. C. & Bailey, T. L. Motif Enrichment Analysis: a unified framework and an evaluation on ChIP data. BMC Bioinformatics 11, 165 (2010).

89. Rauluseviciute, I. et al. JASPAR 2024: 20th anniversary of the open-access database of transcription factor binding profiles. Nucleic Acids Res. 52, D174–D182 (2024).

